# Functional organization of RNA compartmentalization at the synapse

**DOI:** 10.64898/2026.12.12.773597

**Authors:** Marta Florio, Marissa G. Sumathipala, Nolan Kamitaki, Sherif Gerges, Jiahao Huang, Won-Seok Lee, Laveda Chan, Edward Gebara, Heather De Rivera, Xiao Wang, Sabina Berretta, Steven A. McCarroll

## Abstract

Synaptic remodeling requires the rapid local synthesis of proteins that function together in complexes and signaling pathways. Whether transcripts encoding related machinery localize together at individual synapses remains unclear. Using droplet-based barcoding, we profiled mRNAs in over 500,000 synaptosomes from human and mouse cerebral cortex, identifying a network of thousands of transcript pairs recurring together more often than chance predicted. Shared co-occurrence profiles defined modules of mRNAs encoding functionally related proteins, several of which preferentially colocalized among ribosome-associated mRNAs in mouse neuropil. Genes in one module (M01), enriched in postsynaptic density scaffolds, carried an excess of protein-damaging variants in schizophrenia and epilepsy. M01 transcripts were enriched for C-rich 3′ UTR motifs recognized by PCBP2, which localized near postsynaptic sites in human neurons and preferentially bound these mRNAs in synaptosomes. These results provide evidence for mRNA co-organization at the synapse, a potential substrate for coordinated local translation of functionally related proteins.

## Introduction

Synapses are highly compartmentalized structures composed of a large repertoire of proteins that function together within and across organelles, molecular complexes, and signaling pathways^1,2^. Maintaining and remodeling this machinery requires a sustained local supply of new proteins on multiple time scales. Synaptic components are turned over within days to weeks^3,4^, whereas activity imposes a far more acute demand: the spine of a stimulated synapse enlarges within minutes^5,6^, and the resulting increase in synaptic strength persists only if newly synthesized proteins reach the spine within the first few hours of the initial stimulus^5–9^. This demand must be met at each individual synapse, often far from the neuronal cell body: a protein synthesized in the soma may need to travel a millimeter to reach a distal dendritic spine^10^, or centimeters to an axon terminal^11^. Since transport rates scale with travel distance and are constrained by the protein’s half-life, synthesis in the soma alone cannot efficiently meet local demand at the neuron’s periphery, especially in response to activity^10–13^. Neurons, like other highly polarized cells^14,15^, overcome this problem by decentralizing much of protein synthesis, and thousands of distinct transcripts are transported along dendrites and axons^16,17^ to serve as templates for local translation^18,19^.

RNA localization is a widespread strategy in eukaryotic cells to ensure proteins are made where and when they are needed^14,15,20^. In many polarized cell types, this process is further used for placing translation of components of the same complex or pathway under common regulatory control^21,22^, thus provisioning functional units for coordinated responses to local cues. Examples range from photosynthesis-related gene transcripts that accumulate in the apical cap of the giant unicellular alga *Acetabularia acetabulum*^23^, to the mRNAs encoding all seven subunits of the actin-nucleating Arp2/3 complex, which concentrate at the leading protrusions of migrating fibroblasts^24^. In some cases, transcripts can be physically co-packaged, as in *Drosophila* spermatocytes, where four mRNAs encoding axonemal dynein heavy chains complex in granules that pass to spermatids during meiosis and later gather near the tips of the growing flagella^25^. More often, however, mRNAs travel singly^26^ but are directed to a common destination through interactions with the same RNA-binding protein (RBP), allowing diverse transcripts that share a particular sequence motif to undergo a common regulatory fate^22^. In budding yeast, for instance, Puf3 binds a large set of nuclear-encoded mitochondrial mRNAs and promotes their localization to the cytosolic face of the mitochondrial outer membrane^27–29^, while in the developing mammalian neocortex, FMRP binds mRNAs encoding signaling and cytoskeletal regulators at the basal endfeet of radial glia^30^.

Much is known about the RNA content of synapses^19,31,32^; how it differs from that of the soma^16,17,31,33,34^ and between dendritic shafts and spines^35^; how it varies across synapse types, brain regions and layers^31,36–38^, how it is modified by neuronal activity^34,39–43^ and altered in disease^44–48^, and even how it changes with time of day^49^. Yet, beyond compartmental differences, how transcripts are distributed *among individual synapses* remains unclear. mRNAs are not stably anchored at synapses but patrol many transiently^50,51^. Are transcripts within synapses sorted independently of one another, each in proportion to its abundance, or do any combinations of transcripts tend to recur together more often than expected? And if so, do those associations reflect functional relationships among the encoded proteins? Such fine-scale RNA compartmentalization could influence which proteins synapses are poised to synthesize together, both during routine turnover and in response to a local signal.

Since thousands of RNAs localize to synapses yet each transcript is sparse at any given one of them^52,53^, measuring how often particular transcripts occur together at synapses requires profiling many transcript pairs across large numbers of individual synapses. To this end, we applied droplet-based single-cell RNA sequencing^54^ to synaptosomes: synaptic terminals that pinch off and reseal into vesicle-like particles during tissue homogenization, thus retaining the molecular contents of individual synapses^55^. Droplet profiling of individual synaptosomes has previously been attempted to classify synapses by their transcriptomes^56^. Here, we used the approach to ask which mRNAs occur together within individual synaptosomes. The principle is similar to that underlying Proximity RNA-seq^57,58^, in which the physical proximity of nuclear RNAs is inferred from their co-occurrence in subnuclear particles encapsulated within the same droplets. By barcoding the RNA contents of hundreds of thousands of synaptosomes, we quantified RNA–RNA colocalization from the rates at which distinct transcripts shared a droplet barcode, relative to the frequency expected from their individual abundances. Sampling at this scale offsets the sparsity of mRNAs at any one synapse without sacrificing resolution: co-occurrence can be measured even when individual synaptosomes contain few transcripts, while individual droplet barcodes preserve the origin of every detected pair.

## Results

### Scalable droplet-based profiling of RNA from individual synaptosomes

Traditional methods to isolate synaptosomes, such as sucrose gradients or fluorescence-activated sorting^59^, can yield highly pure preparations, but are often labor-intensive, have limited throughput, and may lead to loss of RNA during repeated washes. Sorting of genetically labeled synapses is also not possible when working with archival human brain tissue. We therefore developed a scalable method for the enrichment of RNA-containing synaptosomes, and we used it to isolate synaptosomes from the adult mouse dorsolateral neocortex and the human dorsal anterior cingulate cortex (BA32; **Figure 1A**).

**Figure 1.**
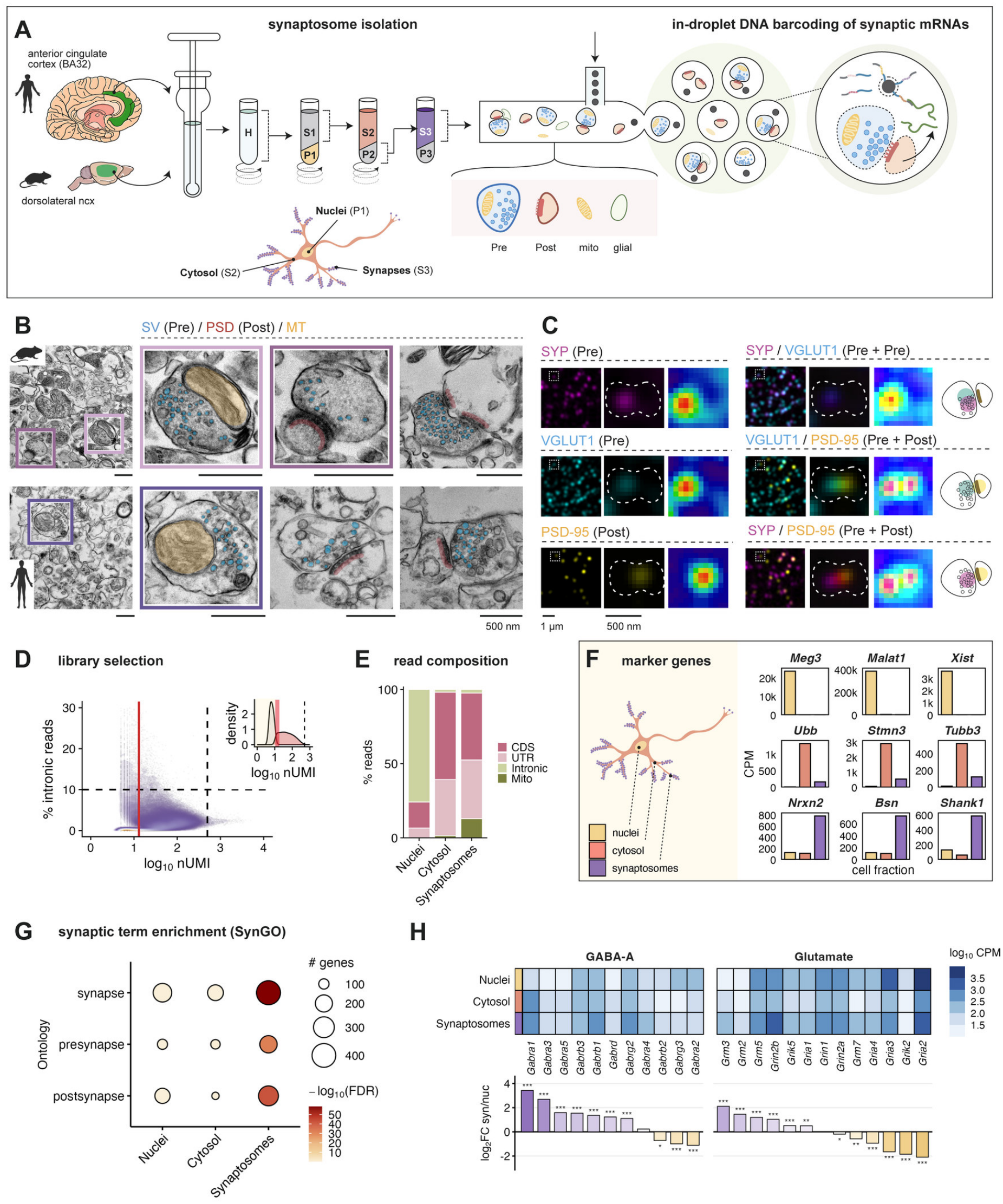
Profiling synaptosome RNA using droplet-based barcoding. (**A**) Workflow for isolation of synaptosomes (left) and in-droplet barcoding of their mRNAs (right). Fresh dorsolateral neocortex from mouse (9 C57BL/6J females, 9–12 weeks) and frozen dorsal anterior cingulate neocortex (BA32) from two unaffected human donors (a 63-year-old woman and a 91-year-old man; **Table S6**) were fractionated by differential centrifugation and filtration to isolate nuclear (P1), cytosolic (S2), and synaptosomal fractions (S3, **Methods**). Synaptosomes were encapsulated with barcoded primers for capture and molecular tagging of resident mRNAs (10x Genomics). Inset: principal subcellular components recovered: presynaptic and postsynaptic membranes (Pre, Post), mitochondria (mito), and minor glial carryover (glial). (**B**) Electron microscopy of synaptosomes from fresh mouse hippocampus (top) and frozen human BA32 (bottom). Left: field views with representative synaptosomes boxed. Right: magnified images showing synaptic vesicles (SV, pseudocolored in blue), mitochondria (MT, gold), and postsynaptic densities (PSD, red). Several synaptosomes retain sealed postsynaptic compartments. Scale bar, 500 nm. Grayscale images in **Figure S1B**. (**C**) Confocal images of mouse synaptosomes captured on glass and immunostained with antibodies for presynaptic (SYP, magenta; VGLUT1, cyan) and postsynaptic (PSD-95, gold) markers. Left: field views. Middle: magnified examples. Dual labeling reveals apposed pre- and post-synaptic compartments. Right: heatmaps of signal intensity (red-blue = high-low). Scale bars: field views, 1 µm; magnified examples, 500 nm. (**D**) Representative mouse synaptosome RNA-seq droplet library. Scatterplot shows log_10_ UMI counts per droplet versus percentage of intron-mapping reads. Each point represents a droplet. Red line denotes the library’s ambient threshold, from a two-component Gaussian mixture of log UMI counts (inset; background, gray; synaptosomes, red); black dashed lines denote the upper bound of 500 UMIs and the 10% intronic-read cut. (**E**) Read composition in nuclear, cytosolic, and synaptosomal mouse libraries. Bars show mean proportions of reads per droplet mapping to coding sequences (CDS), untranslated regions (UTR), introns (Intronic), and mitochondria-encoded transcripts (Mito). (**F**) Expression of compartment-specific marker genes. Nuclear lncRNAs (*Meg3*, *Malat1*, *Xist)*, transcripts for cytoplasmic proteins (*Ubb, Stmn3* and *Tubb3*) and for synaptic proteins (*Nrxn2*, *Bsn*, *Shank1*). Expression is pseudo-bulk UMI counts per million (CPM): each gene’s UMIs summed over all droplets of a fraction, divided by the fraction’s total UMIs. (**G**) Synaptic Gene Ontology (SynGO^2^) enrichment for transcripts enriched in nuclear, cytosolic, or synaptosomal fractions (**Table S1**). Each gene set was tested against the 12,114 genes (of 15,353 detected across the three fractions) with a one-to-one human ortholog. Dot size and color indicate gene counts and statistical significance (–log_10_ FDR), respectively. Synaptosome-enriched RNAs showed the strongest associations with top-level synaptic categories. (**H**) Subcellular distribution of transcripts for GABA-A and glutamate receptor subunits across neocortical nuclei, cytosol, and synaptosomes. Heatmaps show log_10_ CPM of pseudo-bulk expression, as in F. Bars show log_2_ fold change, synaptosomes versus nuclei, from a negative-binomial model with library-size offsets fitted on equal numbers of droplets per fraction (**Methods**, **Table S1**); FDR * < 0.05, ** < 0.01, *** < 0.001.

Cortical tissue was homogenized in a detergent-free isotonic buffer, followed by differential centrifugation and size-selective filtration to separate nuclei (P1), cytosol (S2), and a crude synaptosome fraction (P2). The resuspended P2 fraction was clarified by a final low-speed centrifugation step to remove myelin and aggregates, and the resulting supernatant (S3) constituted the synaptosome-enriched fraction used for subsequent analyses (**Figure 1A**, **Methods**). Western blot analysis, from both human and mouse neocortex, demonstrated that the synaptosome fraction was enriched for synaptic proteins and depleted of nuclear and cytosolic markers. Lamin B2, histone H3, and the neuronal nuclear antigen NeuN were all found to be enriched in the nuclear fraction, as expected, and were undetectable in the synaptosomal fraction. β3-tubulin, a predominantly cytosolic neuronal microtubule protein, was also depleted, while the presynaptic protein synaptotagmin-1 and the postsynaptic protein PSD-95 were enriched (**Figure S1A**). Electron microscopy of mouse and human preparations showed intact, vesicle-filled synaptosomes containing mitochondria and frequently apposed to sealed postsynaptic membranes (**Figures 1B** and **S1B**). High-resolution confocal microscopy of mouse synaptosomes captured on glass slides further resolved presynaptic (synaptophysin, VGLUT1) and postsynaptic (PSD-95) protein markers in adjacent, non-overlapping domains within individual, monodispersed synaptosome particles (**Figure 1C**).

Having verified RNA integrity (**Figure S2A**), we encapsulated particles from the synaptosome-enriched fractions (mouse neocortex and human BA32) using the 10x Genomics single-cell RNA-seq platform^60^ (**Methods**), which tags each captured mRNA with a droplet-specific barcode and a unique molecular identifier (UMI; **Figure 1A**). To distinguish droplets containing synaptosomes from droplets containing only ambient RNA, we fitted a two-component Gaussian mixture model to the UMI counts per droplet within each library and retained droplets that fell above the intersection of the two fitted distributions (**Figures 1D** and **S2B**; **Methods**). The RNA content of the retained droplets was modest (median: 28 UMIs in mouse and 16 in human, **Figure S2C**), consistent with the small size of synaptosomes (<1 µm)^55^ and the small number of mRNA molecules present at individual synapses^52,53^.

We generated 372,419 RNA profiles from synaptosome-containing droplets in mouse neocortex (11 libraries) and 134,719 in human BA32 (3 libraries; **Figure S3A**). To compare RNA profiles across different subcellular compartments, we also generated matched droplet-based RNA-seq datasets from mouse neocortical cytosolic and nuclear fractions (**Methods**).

Unlike single-nucleus profiles, which were dominated by intronic sequences from unspliced pre-mRNA (75.8 ± 3.1% of assigned reads; mean ± SD across droplets), synaptosome profiles were largely composed of sequence reads mapping to coding exons (45.1 ± 10.8%) and UTRs (39.6 ± 10.3%), consistent with mature mRNAs at synapses. Synaptosome profiles carried a substantially higher proportion of mitochondrial-genome-encoded RNA than single-nucleus profiles (12.9 ± 7.7% vs 0.05 ± 0.08%; **Figure 1E**), and were further enriched for ribosomal-protein transcripts (*Rpl* and *Rps* genes; 4.1% of UMIs, against 2.3% in cytosolic and 0.1% in nuclear profiles; **Figure S2D**), consistent with the prevalence of mitochondria at synapses and with the local synthesis of ribosomal proteins in neurites^61,62^.

Nuclear, cytosolic and synaptic marker transcripts partitioned as expected across the three fractions (for instance, the nuclear lncRNAs *Malat1, Meg3 and Xist* were 89- to 890-fold depleted in synaptosomes relative to nuclei, log_2_ fold change −6.5 to −9.8; FDR below 10^−300^; **Figure 1F**, **Table S1**), and transcripts most abundant in the synaptosome fraction (relative to both nuclei and cytosol) were strongly enriched for synaptic annotation terms curated by the Synaptic Gene Ontology (SynGO^2^) consortium (SynGO “synapse”: 2.1-fold over background, FDR = 3.6 × 10^−59^, versus 0.8- and 0.9-fold for nuclear- and cytosol-enriched transcripts; **Figure 1G**, **Table S1**). Transcripts in each fraction, however, encoded a distinctive set of synaptic proteins, suggesting that synaptic protein synthesis is distributed across subcellular compartments^16,33,63^. One interesting example is provided by the contrasting distributions of transcripts encoding alternative α subunits of the GABA-A receptor: *Gabra1* (α1) transcripts were enriched in synaptosomes relative to nuclei, while *Gabra2* (α2) transcripts were enriched in nuclei (log_2_ fold change, synaptosomes versus nuclei: *Gabra1* +3.43, FDR 1.0 × 10^−2^^50^; *Gabra2* −1.11, FDR 7.6 × 10^−7^; **Figure 1H**; **Table S1**). These RNA localization patterns are consistent with the known distributions of the encoded proteins: α1-containing receptors localize to dendritic GABAergic synapses^64^, while α2-containing receptors are more common at perisomatic synapses^64–66^ and axon initial segments^66,67^.

### Droplet co-encapsulation captures colocalization of mRNAs within synaptosomes

We hypothesized that profiling large numbers of synaptosomes in droplets could reveal patterns of RNA–RNA colocalization through a simple principle: transcripts that consistently occupy the same synapses should co-encapsulate more often than expected from their individual abundances (**Figure 2A**). To identify such co-occurrences transcriptome-wide, we applied, within each synaptosome library, hypergeometric tests to every pair of transcripts detected together in at least one droplet. For each pair, the observed co-encapsulation rate was compared to that expected from transcript abundance alone (observed/expected fold change, o/e FC; **Methods**). Out of a median of 4.7 million pairs tested per library, mouse synaptosome profiles yielded a median of 4,758 significant co-occurrence pairs (FDR < 0.01, o/e FC > 1.6). To confirm that this signal indeed required intact synaptosomes, we generated negative-control droplet profiles by encapsulating “free” RNA extracted after synaptosome lysis (**Figure 2B–C**, **Methods**): none of the 800,089 transcript pairs tested in this control reached statistical significance. Across the complete mouse synaptosome dataset, we detected 161,565 transcript co-occurrences among 4,343 genes (at analysis-wide significance: FDR < 0.01, o/e FC > 1.6, called in at least two of 11 libraries), with median o/e FC of 2.8 over the calling libraries and 1.2 after controlling for the number of transcripts per droplet (**Table S3**, **Methods**). In human post-mortem cortical tissue, which had lower per-synaptosome UMI counts (**Figure S2C**), we detected 50,018 co-occurrences among 5,474 genes (significant in at least one of 3 libraries), with median o/e FC 3.8 over the calling libraries, and 2.1 after controlling for the number of transcripts per droplet (**Table S3**).

**Figure 2.**
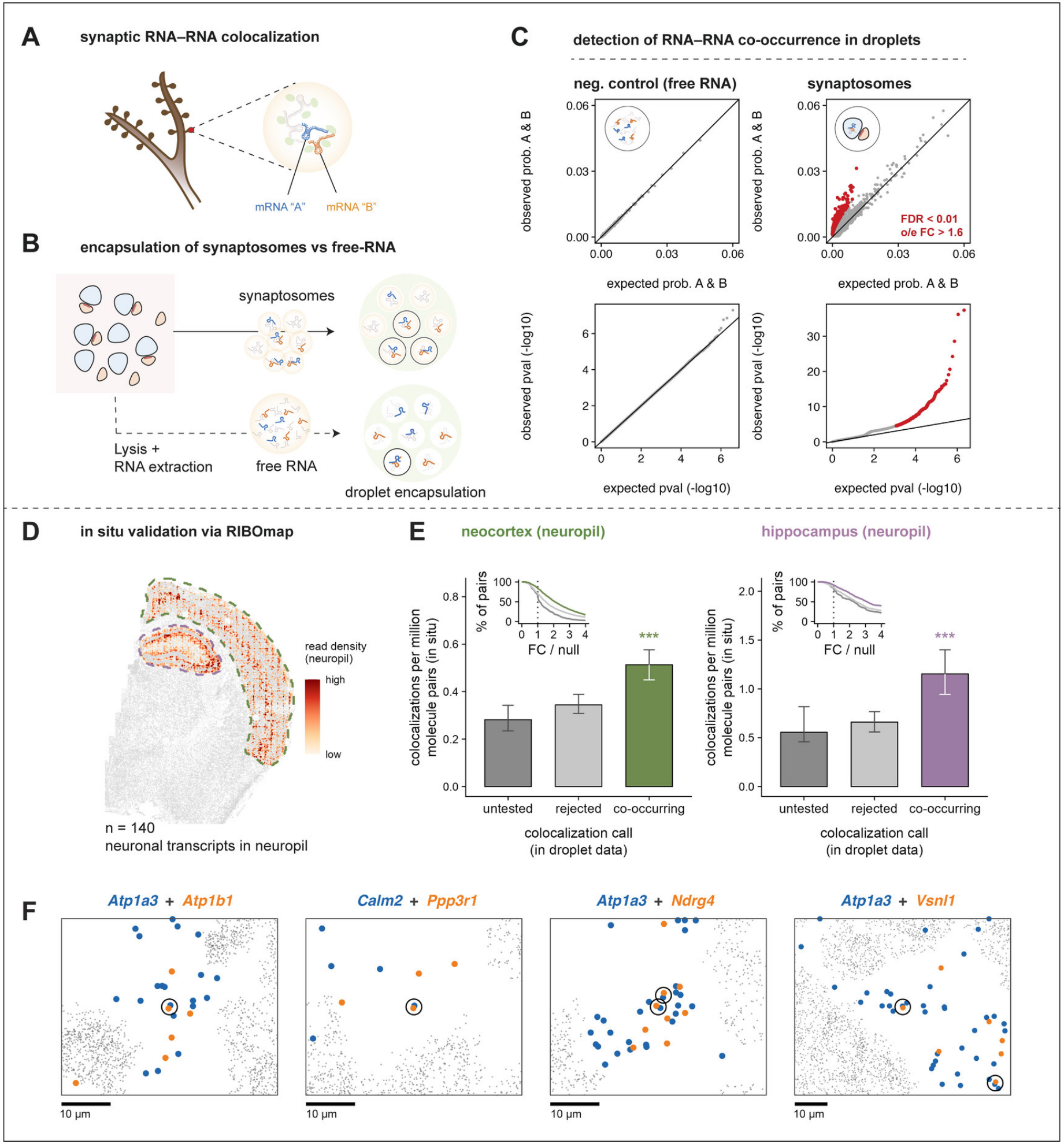
Detection and spatial validation of synaptic RNA–RNA co-occurrences. (**A**) Schematic illustrating proximity of two transcripts (A and B) within a synapse. (**B**) Intact synaptosomes (top) or free RNA from lysed synaptosomes (negative control, bottom) were encapsulated with barcoded primers to enable RNA tagging. (**C**) Pairwise hypergeometric tests compare observed RNA co-occurrence frequencies to null expectations based on marginal abundances of each transcript. The observed/expected fold-change (o/e FC) measures co-occurrence strength. Top: co-occurrence frequencies for all tested transcript pairs in free RNA (negative control, left) and intact synaptosomes (right). Significant pairs (FDR < 0.01, o/e FC > 1.6) are highlighted in red. One non-significant pair per panel lies outside the axis range and is not drawn. Bottom: Q-Q plots comparing observed vs expected –log_10_ p-values for pairs co-detected in at least one droplet (**Methods**). Pairs from free RNA (left) follow the null (diagonal), with no significant co-occurrences; pairs from synaptosomes (right) deviate from it. (**D**) Mouse coronal hemisection from RIBOmap in situ sequencing^69^ (section 1), showing neuropil reads in the two regions of interest (ROIs) analyzed in **E**: neocortex (green outline) and hippocampus (purple outline). Neuropil reads are reads not assigned to a segmented cell body (**Methods**). Within the ROIs, pooled neuropil reads are shown for the 140 neuronal, synaptosome-enriched gene transcripts tested for colocalization in situ (**Tables S1** and **S3**, **Methods**). Color indicates read density (5-µm bins, smoothed over 10 µm). Gray dots show subsampled soma-assigned reads across all genes to outline the section (**Methods**). (**E**) Mean colocalization rate of transcript pairs in neocortical (left) and hippocampal (right) neuropil, summed over both sections. Two molecules from different genes are counted as colocalized when they lie within 1 µm of each other in 3D. The rate is N/(nA × nB), expressed per million molecule pairs. N is the number of colocalized molecule pairs, and nA and nB are the numbers of neuropil molecules of each gene. Co-occurring pairs (green/purple) are the 1,818 droplet-significant synaptosome pairs among 140 neuronal, synaptosome-enriched gene transcripts. Null pairs are drawn from the same gene pool and matched to the co-occurring pairs by abundance (**Methods**). Rejected pairs (n = 3,927; light gray) were tested in droplets but were significant in no library. Untested pairs (n = 1,637; dark gray) were never co-detected in a droplet and therefore never tested. Error bars, 95% bootstrap CI (B = 10,000), resampling genes. Relative to rejected pairs, co-occurring pairs had 49.1% higher colocalization in neocortex (p = 5.7 × 10^−6^) and 74.8% higher in hippocampus (p = 5.8 × 10^−5^). Relative to untested pairs, they had 83.7% (p = 1.8 × 10^−8^) and 109.2% (p = 2.9 × 10^−5^) higher colocalization, respectively (one-sided z-test). Insets: percentage of pairs (y) whose colocalization rate is at least the indicated fold change (x) over the mean rate of untested pairs of similar abundance (dotted line, FC = 1). Pairs with no colocalization are excluded. Colors as in the main panel. ***, p < 0.001 against both null sets. (**F**) Representative colocalization events for four synaptosome pairs. Blue and orange, transcript molecules of the two genes named above each panel; gray, all other neuropil reads. Black circles mark colocalizations, defined as molecules of different genes within 1 µm in 3D. Same-gene reads within 1 µm were first collapsed into single molecules (3D, single linkage, **Methods**). Scale bars, 10 µm.

We next asked whether the synaptosome transcriptomes, and the RNA co-occurrences therein, were reproducible across libraries and species. At the pseudo-bulk level (UMIs summed across all droplets in a library), synaptosome transcriptomes were concordant within species (median Pearson r = 0.73, 45 comparisons among 10 mouse libraries; r = 0.98 between two libraries from one human donor), and conserved between species (median r = 0.60, 20 mouse–human comparisons using one-to-one orthologs; **Figure S3B**, **Methods**). RNA–RNA co-occurrences were also reproducible across libraries, within and across species. Within transcript-abundance strata (Cochran–Mantel–Haenszel; **Methods**), gene–gene pairs significant (FDR < 0.01) in one mouse library had 7.7-fold higher odds of significance in a second mouse library, and 2.5-fold higher odds of being significant in a human library than abundance-matched pairs tested in both libraries but not significant in the first. The odds ratio was > 1 in all mouse–mouse (n = 45) and mouse–human (n = 20) comparisons (**Figure S3C**; **Methods**).

To help resolve the cell-type provenance of the transcripts involved in these RNA–RNA pairings, we assigned each transcript to a cell class from its expression in the *Allen Brain Cell Atlas of the adult mouse brain*^68^ (10x scRNA-seq of dissociated whole cells, **Methods**), and classified each pair by the classes of its two partners (**Tables S2** and **S3**). Among pairs in which both transcripts could be assigned to a cell class, 85% in mouse and 79% in human joined two neuronal transcripts, and fewer than 2% joined two glial transcripts (**Figure S2E**). The full, annotated RNA–RNA co-occurrence datasets from human and mouse neocortex synaptosomes are provided in **Table S3** and are freely available through the **Synaptic RNA Co-occurrence Explorer** (https://synseq-mccarrolllab.shinyapps.io/proxSyn), a web resource that we developed for interactive exploration of RNA co-occurrence networks. All statistically significant RNA–RNA co-occurrences are rendered as explorable graphs (with genes as nodes and significant co-occurrence relationships between transcripts as edges). Users can query individual genes or gene sets, visualize RNA neighborhoods, compare co-occurrence patterns between human and mouse across cell types of interest, and perform connectivity-based enrichment analyses.

### RNA pairs that co-occur in droplets preferentially colocalize in situ among ribosome-associated transcripts in neocortical and hippocampal neuropil

To test whether transcripts that co-occurred significantly in synaptosomes also colocalized among locally translated RNAs in intact brain tissue, we analyzed spatial translatomic data independently generated by ribosome-bound mRNA mapping (RIBOmap^69^) from two coronal hemisections of an adult mouse brain. RIBOmap is a multiplexed in situ sequencing technique that selectively profiles ribosome-associated mRNAs by requiring spatial proximity between a target transcript and 18S rRNA.

To focus on transcripts locally translated in neuronal processes (not in cell somata), we restricted the spatial analysis to the neuropil (**Methods**), where synapses reside, and analyzed RNA colocalization in two regions: the neocortex, from which the synaptosomes derive, and the hippocampus, whose laminar organization naturally separates neuronal somata from their processes. As a test set, we selected 140 neuronal, synaptosome-enriched transcripts (**Table S1**) with sufficient RIBOmap coverage (>300 neuropil transcript molecules per gene per region; **Figure 2D**, **Table S3**, **Methods**). Among these, 1,818 RNA–RNA pairs had been significant in the droplet analysis (FDR < 0.01, o/e FC > 1.6, at least two libraries). We compared these pairs with two sets of pairs among the same 140 genes, stratified by abundance: 3,927 pairs that had been tested in droplets but were rejected (significant in no library), and 1,637 pairs that never shared a droplet and thus were never tested. For each pair, we quantified spatial colocalization as the number of instances in which molecules of the two transcripts lay within 1 µm of each other in three dimensions, divided by the product of the two genes’ molecule counts (**Methods**). Colocalization among pairs significant in droplets, compared to the null set of rejected pairs, was 49% higher in neocortex (p = 5.7 × 10^−6^) and 75% higher in hippocampus (p = 5.8 × 10^−5^); and even higher against the set of untested pairs: 84% higher in neocortex (p = 1.8 × 10^−8^) and 109% higher in hippocampus (p = 2.9 × 10^−5^; Figure 2E).

Several RNA pairs that co-occurred significantly in synaptosomes and colocalized in the neuropil encode proteins that function in the same complex or pathway. For example, *Atp1a3–Atp1b1* encode the catalytic α3 and non-catalytic β1 subunits of the Na^+^/K^+^-ATPase, and *Calm2–Ppp3r1* encode calmodulin and the regulatory subunit of its Ca^2+^-dependent effector calcineurin (**Figure 2F, Table S3**). In situ, each observed colocalization represents events in which two mRNAs engaged with ribosome machinery lay within 1 µm of each other, consistent with local synthesis at nearby sites.

### RNA co-occurrence profiles resolve functionally coherent modules

To investigate whether, beyond individual transcript pairs, synaptic RNAs form larger, biologically coherent systems, we asked whether any groups of transcripts with similar co-occurrence profiles encode proteins involved in common biological functions.

To identify such transcript neighborhoods, we used the higher-powered mouse synaptosome dataset to construct a gene-by-gene correlation matrix of strong transcript co-occurrence relationships (8,311 pairs with o/e FC ≥ 5 among 1,962 genes, hereafter the background set used for all module-wise downstream analyses). We then clustered transcripts according to the similarity of their co-occurrence profiles (**Figure 3A**, **Methods**), with hierarchical partitioning refined by k-means clustering (**Methods**). We next asked whether any of the resulting clusters were enriched for shared biological functions relative to the background set (FDR < 0.05). For downstream analyses, we selected 12 such clusters (hereafter modules M01–M12, 284 genes in total, selection criteria in **Methods**) whose members also showed overlap with known protein–protein interactions (STRING v12.5^70^; **Methods**; **Figure 3A–B**; **Table 1**). The complete set of initial clusters, the composition and functional annotations of the selected modules, their overlap with protein–protein interactions (**Figure 3B**), and conservation in human synaptosomes (**Figure S3D**), are reported in **Table S4.**

**Figure 3.**
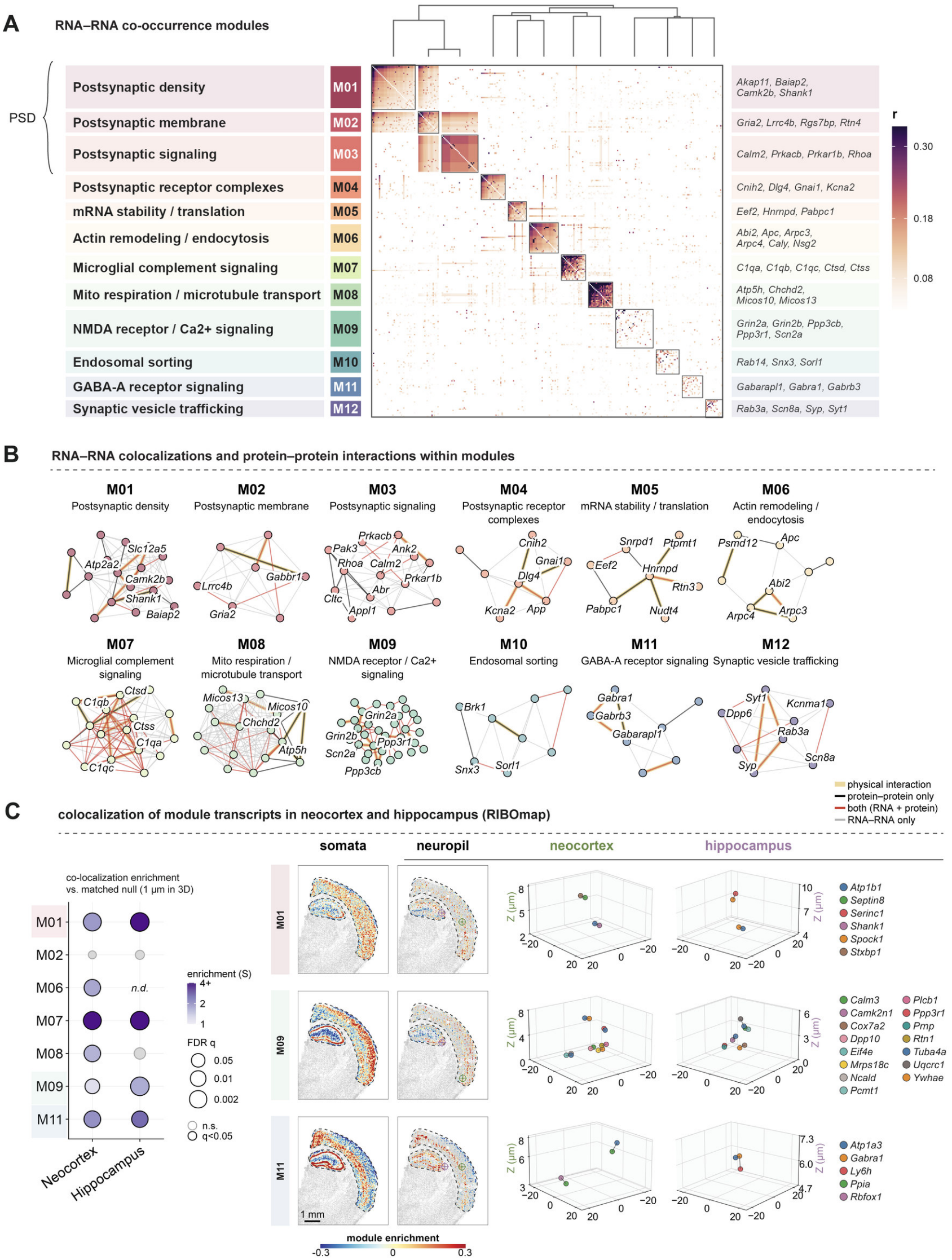
Synaptic RNA co-occurrence modules. **(A)** Modules of synaptosomal RNAs with similar co-occurrence profiles in droplets (“co-occurrence modules”). Co-occurrence profiles were constructed for 1,962 transcripts with at least three partners in pairs replicated in at least two libraries, with mean o/e fold change ≥ 5 across the calling libraries (8,311 pairs). Transcripts were hierarchically clustered on Spearman correlations between profiles (correlation distance; Ward.D2, k = 140). Module membership was refined by agreement with an independent k-means clustering of the same correlation profiles (**Methods**). The heatmap shows correlations between profiles for 263 of the 284 transcripts in the 12 modules (M09 is drawn as its 30-transcript core plus *Ppp3r1*; full memberships in **Table S4**). Modules are ordered by hierarchical clustering of their profile correlations across all transcripts in the analysis (dendrogram above; Ward.D2). Within each module, transcripts are ranked by their mean correlation with other members, highest first. Color indicates Spearman r, capped at 0.34 (the 99.7th percentile of plotted values); the diagonal and values below 0.02 are white. Functional labels are shown on the left and representative genes on the right. The bracket marks the three postsynaptic modules (PSD). (**B**) Per module, transcript co-occurrences (RNA–RNA) are overlaid on protein–protein interactions (PPI; STRING v12.5^70^, mouse, combined score ≥ 400). Nodes are module genes with ≥1 within-module PPI, colored by module. Edges are colored by evidence: protein–protein (black), RNA–RNA co-occurrence (gray), or both (red). A yellow halo marks pairs in STRING’s physical subnetwork (i.e. proteins reported to bind or share a complex, **Methods**). (**C**) In situ validation of module transcript colocalization by RIBOmap^69^ (section 1), neocortex and hippocampus. Left: Spatial colocalization enrichment (S) for each module and region, calculated as the fraction of a module’s molecules within 1 µm (3D) of a molecule of another gene in the module, divided by the same fraction under an abundance-matched swap null (1,000 permutations). Fill, S for significant results; size, −log_10_ q (permutation p, Benjamini–Hochberg within region); black ring, q < 0.05; gray ring, not significant; n.d., not testable (**Methods**). Seven modules were testable, of which six showed significant colocalization. Middle: Whole-hemisection maps of M01, M09 and M11 enrichment in somata and neuropil. Enrichment is module read count relative to local read density, computed separately for soma-assigned and neuropil reads in 5-µm bins and smoothed (σ = 16 µm). Dashed outlines mark neocortex (green) and hippocampus (purple); gray silhouettes show all somata, and ⊕ symbols mark inset locations. Right: 3D views of 50 µm windows containing dense transcript colocalization in neocortex (green) and hippocampus (purple). Pairs of same-module transcripts within 1 µm are shown at their measured coordinates, colored by gene and connected by lines. Scale bar, 1 mm.

**Table 1.** RNA co-occurrence modules. **Genes:** number of gene transcripts in each module (284 in total). **RNA–RNA co-occurrences:** number of RNA–RNA pairs in the module with significant co-occurrence (FDR < 0.01, o/e FC > 1.6, in at least two libraries), out of all n(n − 1)/2 possible pairs for the module. **STRING pairs (physical):** gene pairs of the module linked in the STRING v12.5 mouse functional network and, in parentheses, in its physical subnetwork (combined score ≥ 400). **Functional enrichment:** representative terms enriched in the module at FDR < 0.05 against the 1,962-gene network background (module genes in the term / module genes tested; FDR). All enriched terms are in **Table S4**. **In situ co-localization:** enrichment S of the module in RIBOmap neuropil, by region (BH q; **Figure 3C**). A single n.t. or n.s. applies to both regions. Module M01 scores are highlighted in bold in both regions. **Rare-variant burden:** disorders in which the constrained genes of the module are enriched for rare variants and remain so after removal of the two largest contributing genes (**Figure 4A**), followed by the genes that each contribute at least 10% of the excess, in decreasing order (**Figure 4B**). Associations that are above background, but do not survive the 2-gene removal rule are shown in parentheses, with the two genes that carry them (Figure S5). **RBP motifs in 3′ UTRs:** RNA-binding proteins whose in vitro-defined motifs (RNA Bind-n-Seq, 79 proteins; RNAcompete, 76 proteins) are enriched in the 3′ UTRs of each module at FDR < 0.05 (rate ratio; FDR; **Figure 5B**). Bold, significant in both assays (PCBP2 in M01). See also **Figures 5A–B** and **S6A**. **Abbreviations:** n.t., not testable (too few genes with in situ coverage in RIBOmap analysis, or fewer than five constrained genes in burden analysis; M07, the non-neuronal (microglial) module, was not tested for RBP motifs); n.s., not significant; SCZ, schizophrenia; EPI, epilepsy; BP, bipolar disorder; ASD, autism spectrum disorder; DD/ID, developmental disorders and intellectual disability. Tests are described in the **Methods**; all statistics are in **Tables S3–S5**.

| **Module** | **Function** | **Genes** | **Lead genes** | **RNA–RNA co-occurrences** | **STRING pairs (physical)** | **Functional enrichment (genes in term / genes tested; FDR)** | **In situ co-localization, S (q)** | **Rare-variant burden** | **RBP motifs in 3′ UTRs (rate ratio; FDR)** |
|---|---|---|---|---|---|---|---|---|---|
| **M01** | Postsynaptic density | 36 | *Shank1, Baiap2, Ank3, Akap11, Nrxn2, Stxbp1, Camk2b, Atp2a2, Atp1b1, Slc12a5* | 161 of 630 | 15 (6) | SynGO: **postsynaptic density** (6/36; 0.024)<br>Reactome: ion transport by P-type ATPases (3/20; 0.012)<br>PANTHER: ionotropic glutamate receptor pathway (3/8; 0.0049) | **Neocortex: 2.01 (0.0035)**<br>**Hippocampus: 5.44 (0.002)** | **SCZ** (AKAP11, PTPRT, ANK3, SHANK1)<br>**EPI** (STXBP1, SLC12A5, ATP2A2)<br>(BP: AKAP11, SHANK1)<br>(DD/ID: STXBP1, CAMK2B) | Bind-n-Seq: **PCBP2** (1.68; 8.6e-04), THUMPD1 (1.66; 0.0044), PCBP4 (1.38; 0.047)<br>RNAcompete: **PCBP2** (1.64; 0.0024) |
| **M02** | Postsynaptic membrane | 17 | *Gria2, Lrrc4b, Rtn4, Rgs7bp* | 74 of 136 | 5 (2) | SynGO: postsynaptic density (4/17; 0.015)<br>SynGO: postsynaptic density membrane (4/17; 0.0041)<br>SynGO: regulation of postsynaptic membrane potential (3/17; 0.002) | n.s. | n.s. | Bind-n-Seq: RBFOX2 (1.38; 0.028)<br>RNAcompete: HNRNPLL (1.67; 0.028) |
| **M03** | Postsynaptic signaling | 30 | *Prkacb, Prkar1b, Rhoa, Abr, Pak3, Calm2, Calr* | 40 of 435 | 13 (1) | SynGO: postsynaptic density (5/28; 0.032)<br>KEGG: Ras signaling pathway (4/15; 0.0067)<br>Reactome: RHO GTPase cycle (4/17; 0.036)<br>GO: endocytic vesicle (4/29; 0.017) | n.t. | n.s. | n.s. |
| **M04** | Postsynaptic receptor complexes | 20 | *Dlg4, Cnih2, Kcna2, Gnai1* | 21 of 190 | 6 (4) | SynGO: process in the postsynapse (4/20; 0.043) | n.t. | (ASD: DLG4, KCNA2) | RNAcompete: RBMS3 (1.76; 0.033) |
| **M05** | mRNA stability / translation | 15 | *Pabpc1, Hnrnpd, Eef2* | 3 of 105 | 7 (4) | GO: RNA binding (6/15; 0.036) | n.t. | n.t. | n.s. |
| **M06** | Actin remodeling / endocytosis | 24 | *Arpc3, Arpc4, Abi2, Apc, Nsg2, Caly* | 32 of 276 | 6 (4) | KEGG: regulation of actin cytoskeleton (4/11; 0.0043) | Neocortex: 1.83 (0.011)<br>Hippocampus: n.t. | n.s. | n.s. |
| **M07** | Microglial complement signaling | 20 | *C1qa, C1qb, C1qc* | 71 of 190 | 47 (9) | GO: complement activation, classical pathway (3/20; 3.6e-05)<br>WikiPathways: microglia pathogen phagocytosis (5/14; 3.9e-08) | Neocortex: 26.61 (0.0035)<br>Hippocampus: 39.58 (0.002) | n.s. | n.t. |
| **M08** | Mito respiration / microtubule transport | 20 | *Micos10, Micos13, Atp5h, Chchd2, Kif5c, Kif21a* | 143 of 190 | 29 (6) | WikiPathways: electron transport chain (4/9; 0.0069) | Neocortex: 1.69 (0.010)<br>Hippocampus: n.s. | n.t. | n.s. |
| **M09** | NMDA receptor / Ca<sup>2+</sup> signaling | 52 | *Grin2a, Grin2b, Scn2a, Calm3, Ppp3cb, Ppp3r1, Slc25a3, Olfm1* | 596 of 1,326 | 138 (48) | KEGG: long-term potentiation (6/32; 4.6e-04), calcium signaling pathway (6/32; 0.0034), glutamatergic synapse (5/32; 0.011)<br>GO: respiratory chain complex (10/50; 3.5e-04) | Neocortex: 1.19 (0.041)<br>Hippocampus: 1.78 (0.002) | SCZ (GRIN2A, SCN2A, SLC25A3, RTN1)<br>(ASD, DD/ID: SCN2A, GRIN2B) | n.s. |
| **M10** | Endosomal sorting | 19 | *Snx3, Sorl1, Rab14* | 22 of 171 | 5 (1) | GO: actin binding (4/19; 0.042) | n.t. | n.s. | n.s. |
| **M11** | GABA-A receptor signaling | 17 | *Gabra1, Gabrb3, Gabarapl1, Atp1a3, Ost4, Krtcap2* | 20 of 136 | 5 (4) | KEGG: GABAergic synapse (3/11; 0.0078) | Neocortex: 2.15 (0.0093)<br>Hippocampus: 2.75 (0.012) | DD/ID (ATP1A3, GABRA1, GABRB3)<br>(EPI, ASD: GABRA1, GABRB3) | n.s. |
| **M12** | Synaptic vesicle trafficking | 14 | *Syt1, Rab3a, Syp, Scn8a, Kcnma1, Dpp6* | 25 of 91 | 7 (3) | SynGO: synaptic vesicle exocytosis (3/14; 0.0035), presynaptic active zone (3/14; 0.0099)<br>GO: neuronal action potential (3/14; 0.0075) | n.t. | (ASD: KCNMA1, SCN8A)<br>(DD/ID: SCN8A, SYT1) | n.s. |

Functional enrichments in these modules revealed constellations of cellular processes, synaptic components, and pathways, rather than signatures distinguishing distinct synaptic classes. Overall, modules were dominated by functional terms associated with the postsynapse (SynGO “postsynapse”, 1.6-fold enrichment relative to the 1,962-gene background, q = 1.1 × 10^−4^), with four modules (M01–M04) enriched for transcripts encoding postsynaptic proteins (**Tables 1** and **S4**). Three of these (M01–M03), and no others, were enriched for components of the postsynaptic density (PSD; SynGO “postsynaptic density”, M01 q = 0.024, M02 q = 0.015, M03 q = 0.032), captured distinct aspects of its molecular organization, and partitioned together on a single branch of the clustering tree (**Figure 3A**).

Module M01 brought together transcripts encoding PSD scaffolds (SHANK1, IRSp53, ankyrin-G), signaling proteins (CaMKIIβ, PTPRT) and ion pumps and transporters (Na^+^/K^+^-ATPase β1, KCC2, SERCA2). M02 contained transcripts for membrane-associated proteins, including the AMPA and GABA-B receptor subunits GluA2 and GABBR1, the adhesion protein NGL-3, Nogo-A and R7BP. M03 was instead distinguished by intracellular signaling proteins, including PKA subunits and regulators and effectors of Rho-family GTPases. The fourth postsynaptic module, M04, included transcripts for PSD-95, its binding partner Kv1.2, the AMPA receptor auxiliary subunit cornichon-2 and Gαi1.

Two other modules combined neurotransmitter receptor components with proteins involved in other cellular processes. M09 brought together transcripts encoding the NMDA receptor subunits GluN2A and GluN2B, calmodulin, and the calcineurin subunits Aβ and B1, alongside ten mitochondrial respiratory-chain subunits spanning complexes I, III and IV and ATP synthase. M11 contained the GABA-A receptor subunits α1 and β3, GABARAPL1 and the neuronal Na^+^/K^+^-ATPase α3 subunit, together with two components of the oligosaccharyltransferase complex, OST4 and KCP2. The remaining modules encompassed presynaptic machinery (M12), mRNA stability and translation (M05), actin regulation (M06), mitochondrial respiration and organization (M08), endosomal sorting (M10) and microglial complement signaling (M07; **Figure 3**, **Tables 1 and S4)**.

The RNA co-occurrence patterns underlying these functional enrichments could in principle reflect cell-type composition, rather than patterns of subcellular co-organization, as transcripts co-expressed within a specific cell type in a heterogeneous tissue would also tend to co-occur more frequently in synaptosomes derived from that population. To assess the possibility that shared cell type provenance might stratify module memberships, we mapped module genes onto the Allen Brain Cell Atlas of the adult mouse brain^68^ and quantified their expression across 15 cell classes in the neocortex (**Figure S4**, **Table S4**, **Methods**). Only transcripts of the microglial module M07 were highly and concertedly cell-type-restricted: 16 of its 20 covered transcripts were most highly expressed in microglia, and 15 were virtually undetected in other cell classes (median z = +3.4; q = 2.3 × 10^−3^; **Figure S4**, **Table S4**). Transcripts of the neuronal modules, in contrast, were expressed broadly across neuronal classes and depleted in non-neuronal classes (**Figure S4**; **Table S4**). No neuronal subtype dominated any module, and subtype-specific transcripts did not define or stratify the modules (**Figure S4**, **Table S4**, **Methods**). Therefore, while shared cell-type provenance cannot be excluded for individual transcript pairs, it was not a discernible source of module structure.

To validate these modules in situ, we asked whether transcripts belonging to the same module preferentially colocalized in RIBOmap data from neocortical and hippocampal neuropil. Seven of the twelve modules had sufficient neuropil coverage to be tested in at least one region; for each, we quantified the fraction of transcript molecules located within 1 µm of a transcript from another gene in the same module, and compared this value with a null distribution generated by replacing each module gene with a non-module gene of similar transcript abundance (1,000 abundance-matched permutations, **Methods**). Six of the seven tested modules showed significant colocalization of their transcripts at sub-micron scale within the neocortex (FDR < 0.05), and four (M01, M07, M09, M11) within both neocortex and hippocampus (**Figure 3C**).

### Genetic risk variants for brain disorders are concentrated in RNA co-occurrence modules

If transcripts within an RNA co-occurrence module encode proteins that serve related local functions, then genetic variants distributed across genes of the same module might contribute to risk for the same disorders. We thus asked whether patterns of synaptic RNA co-occurrence might concentrate genetic vulnerability to specific neuropsychiatric and neurodevelopmental disorders.

To test this, we analyzed rare protein-damaging variants from the largest available exome sequencing studies for five brain disorders: schizophrenia (SCHEMA releases 1^71^ and 2^72^, merged at the variant level; 92,288 affected individuals, 212,390 unaffected controls; **Methods**), epilepsy (Epi25^73^; 20,979 affected vs. 33,444 unaffected), bipolar disorder (BipEx 2.0^74^; 64,435 affected, 168,101 unaffected), autism spectrum disorder (ASC^75^; 63,107 de novo variants in 38,680 probands), and developmental disorders and intellectual disability (DD/ID^76^; 31,058 parent–offspring trios). Analyses were restricted to genes under strong loss-of-function constraint (probability of loss-of-function intolerance, pLI > 0.9; *gnomAD v4.0*^77^), which are enriched for protein-damaging, pathogenic mutations^78,79^. For schizophrenia, epilepsy, and bipolar disorder, the frequencies of rare damaging mutations in affected individuals were compared with those in unaffected controls (odds ratio); for autism and DD/ID (for which affected individuals are often ascertained together with parents for DNA studies), counts of de novo mutations were compared with those expected from per-gene mutation rates (rate ratio; **Methods**).

Genes encoding synaptosomal transcripts were enriched for protein-damaging mutations in each of the five disorders. Among the 1,962 genes used to define RNA co-occurrence modules (the background for all module-set analyses; **Figure 3A**), constrained genes carried an excess of rare damaging variants in individuals with schizophrenia (OR = 1.47, p = 2.4 × 10^−1^^29^), epilepsy (OR = 1.27, p = 5.0 × 10^−33^), and bipolar disorder (OR = 1.08, p = 3.0 × 10^−5^); as well as an excess of de novo mutations in autism (rate ratio = 2.56, p = 7.6 × 10^−237^) and DD/ID (rate ratio = 2.15, p < 10^−300^; **Figure S5**).

We next asked whether any specific RNA co-occurrence module, for any disorder, concentrated risk beyond this already-enriched synaptic background. For any hits, we asked whether the signal arose from many of the genes in a module: each association was recalculated after omitting one gene at a time, and then again after jointly omitting the two genes contributing the largest share of the module’s excess enrichment (**Methods**; **Figures 4A–C**, **S5**).

**Figure 4.**
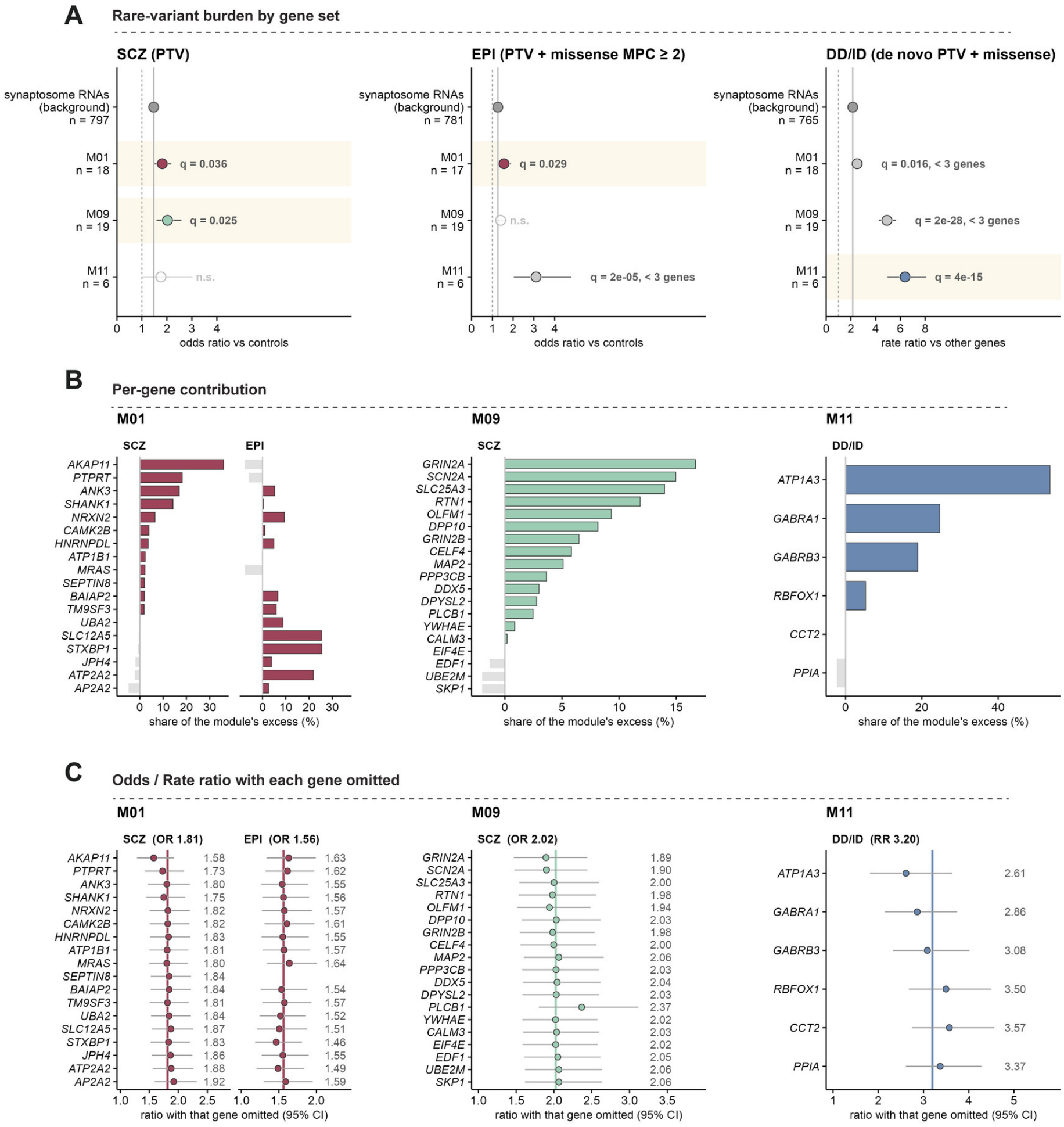
Synaptic RNA co-occurrence modules concentrate damaging risk variants for brain disorders. Rare-variant burden analysis for the three modules (M01, M09, M11) associated at module-level with at least one brain disorder. For schizophrenia (SCZ; SCHEMA releases 1^71^ and 2^72^ merged at the variant level, **Methods**), analysis uses protein-truncating variants (PTV). For epilepsy (EPI; Epi25^73^), both PTV and damaging missense variants (MPC ≥ 2). Both analyses report case–control odds ratios (**Methods**). For developmental disorder and intellectual disability (DD/ID^76^) de novo PTVs and all missense variants were used (MPC annotations were unavailable); burden is the rate ratio of observed mutations in the test sets vs all other genes. An association is considered module-level if burden exceeds the synaptosomal background and remains significant after removing its two largest contributing genes (**Methods**). Analysis used constrained genes (gnomAD v4.0^77^ pLI > 0.9), and modules with at least 5 constrained genes (ten of twelve in SCZ and EPI, nine in DD/ID; M05 and M08 were excluded in every cohort, M07 in DD/ID). (**A**) Burden of M01, M09 and M11 in each cohort, with 95% confidence intervals. The top row and solid gray line indicate the synaptosomal background: the constrained genes of the 1,962-gene clustering frame present in each cohort (797 in SCZ, 781 in EPI, 765 in DD/ID). The dashed line at 1 marks no excess relative to controls for SCZ and EPI, or to the mutation-rate-normalized reference for DD/ID. The q values indicate comparison against background for each module. n.s., not significant against the background; “< 3 genes”, significant against the background but not after removing the module’s two largest contributors. (**B**) Each gene’s share of the module’s excess burden (%) for the four module-level associations: M01 with SCZ and with EPI, M09 with SCZ, and M11 with DD/ID. Pale gray bars below zero indicate genes with variants more frequent in controls (SCZ, EPI) or fewer de novo variants than expected (DD/ID). (**C**) Leave-one-gene-out analysis. The module odds ratio or rate ratio was recalculated after removing each gene in turn (95% confidence intervals); the vertical line and facet title give the whole-module estimate against the cohort reference (SCZ, EPI; as in **A**) or, for DD/ID, against the other constrained background genes. See **Figure S5** for the full screen: every module in five cohorts.

Ten of the twelve modules had enough constrained genes to be tested (≥5) in schizophrenia, epilepsy and bipolar disorder, and nine in autism and DD/ID. Three carried a robust disorder association, all among the RIBOmap-validated modules whose transcripts colocalized in both neocortical and hippocampal neuropil (**Figure 3C**, **Figures 4A** and **S5**, **Tables 1** and **S4**). M01 (PSD scaffolds and ion transporters) associated with schizophrenia (OR vs. controls = 1.81, q = 1.5 × 10^−9^; vs. background = 1.27, q = 0.036) and epilepsy (OR vs. controls = 1.56, q = 3.4 × 10^−5^; vs. background = 1.32, q = 0.029); M09 (NMDA/Ca^2+^ signaling) with schizophrenia (OR vs. controls = 2.02, q = 4.7 × 10^−8^; vs. background = 1.42, q = 0.025); and M11 (GABA-A signaling) with DD/ID (rate ratio vs. all genes = 6.37, q = 4.4 × 10^−31^; vs. background = 3.20, q = 3.9 × 10^−15^). The genetic burden was distributed across multiple genes in each of the four module–disorder associations: all remained significant after removal of the two strongest contributors (**Figures 4A** and **S5**, **Table S4**). No module-level association was identified for bipolar disorder or autism (**Figure S5**, **Methods**).

M01 was associated with two disorders; the underlying genetic signals implicated different genes affected by distinct kinds of damaging variants (**Figure 4A–B** and **Figure S5**). The excess of genetic variants in schizophrenia arose from protein-truncating variants and was led by *AKAP11* (36% of burden), an established schizophrenia and bipolar risk gene^80^, followed by *PTPRT* (18%) and *ANK3* (17%). The epilepsy excess arose from damaging missense variants, predominantly in *STXBP1* (25%), *SLC12A5* (25%) and *ATP2A2* (22%).

The concentration of disease-associated variants across multiple genes within these modules, the co-occurrence of their transcripts at synapses, and the local functions that the encoded proteins jointly support, suggest that the genetic effects in these disorders converge upon shared biological processes more specific than synaptic function as a whole.

### PCBP2 binding motifs are enriched in the schizophrenia-associated postsynaptic-density module M01

Coordinated RNA localization and translation are often mediated by interactions between RNA-binding proteins (RBPs) and sequence motifs in the 3′ UTRs of the RNAs with which they associate^34,51^.

To ask whether transcripts within the same RNA co-occurrence module share RBP binding sites, we screened their 3′ UTR sequences for RBP motifs defined by captured k-mers in two independent, published in vitro binding assays: ENCODE RNA Bind-n-Seq^81^ and RNAcompete^82,83^. Analysis was restricted to RBPs expressed in neurons (79 in Bind-n-Seq and 76 in RNAcompete), and to the 15 most enriched motifs for each RBP (**Figure 5A**, **Methods**). For each of the 11 neuronal modules, we tested whether RBP motifs occurred at higher density than in the background set of synaptic transcripts used to identify the RNA modules (n = 1,962; 1,941 with an annotated 3′ UTR), accounting for 3′ UTR length (**Figure 5B**, **Table S5**, **Methods**).

**Figure 5.**
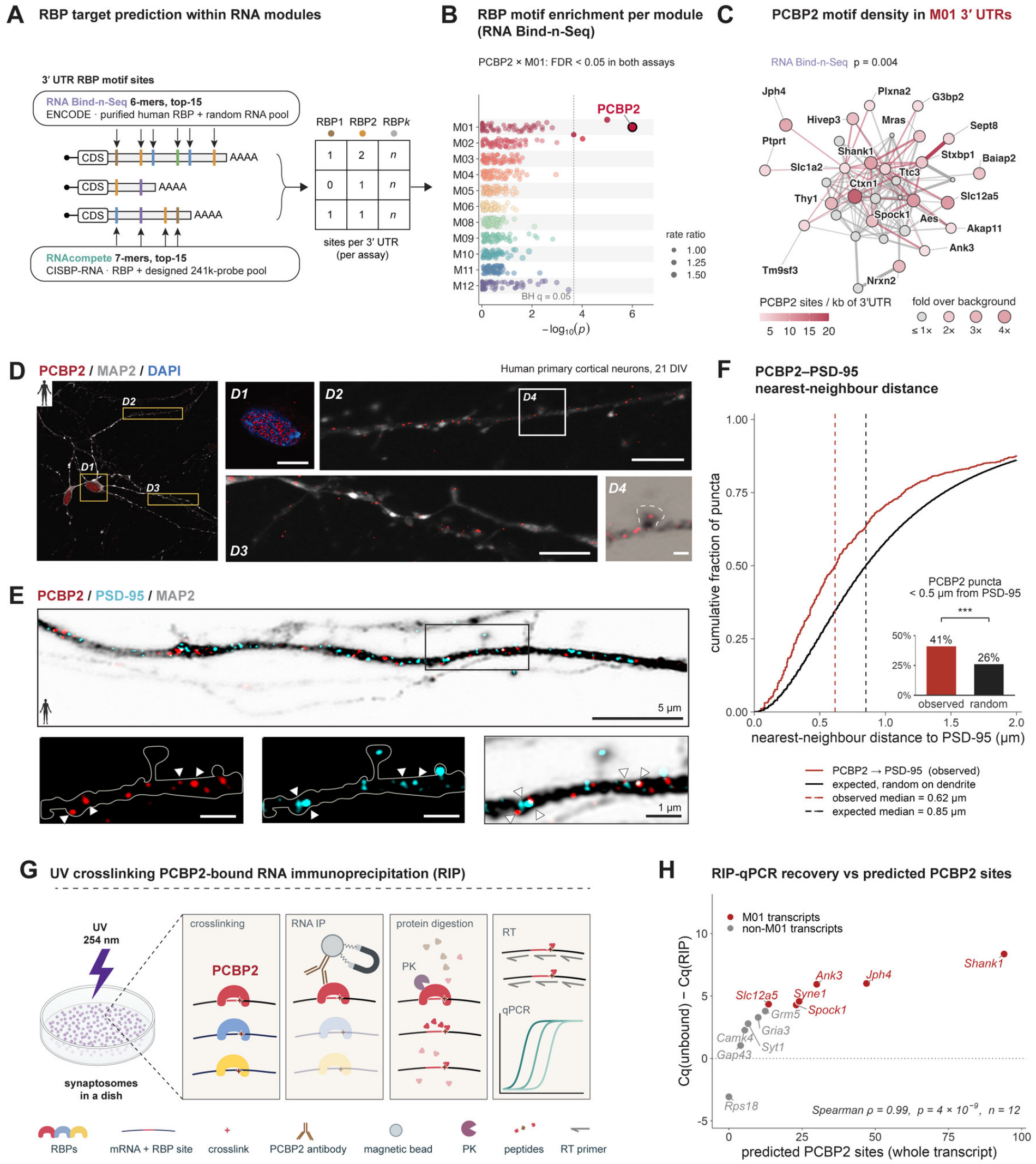
PCBP2 lies near postsynaptic sites and binds M01 transcripts in synaptosomes. (**A**) Design of the RNA-binding protein (RBP) motif screen. For each RBP, the 15 highest-affinity k-mers from each of two in vitro binding datasets were taken as its bound set: RNA Bind-n-Seq (6-mers; ENCODE^81^) and RNAcompete (7-mers; CISBP-RNA^82,83^). Non-overlapping occurrences were counted in the 3′ UTR of every synaptosomal transcript, and each module was tested for a higher site count than the other transcripts of the clustering background (n = 1,941 transcripts with an annotated 3′ UTR) with 3′ UTR length as a covariate (quasi-Poisson, one-sided). The two assays were screened separately, and an RBP–module pair was called a hit only if it passed FDR in both (**Methods**). (**B**) RNA Bind-n-Seq screen: 79 neuronally expressed RBPs × 11 neuronal modules (869 tests; **Methods**). Each point is one RBP × module test; point size, rate ratio; dashed line, Benjamini–Hochberg q = 0.05 across all tests. Four tests pass: PCBP2, THUMPD1 and PCBP4 in M01, and RBFOX2 in M02. PCBP2 × M01 (red, black outline; rate ratio 1.68, q = 0.0009) is the only test that also passes in the RNAcompete screen (rate ratio 1.64, q = 0.0024; **Figure S6A**). (**C**) M01 co-occurrence network. Nodes are M01 transcripts with at least one co-occurrence partner within the module (33 of 36). Node color, density of PCBP2 Bind-n-Seq 6-mers in the 3′ UTR (sites/kb); node size, fold over the pooled non-M01 3′ UTRs (n = 1,905, 2.37 sites/kb). Transcripts with more sites than their 3′ UTR length predicts are labeled (21 of 36); red edges join two such transcripts. (**D**) PCBP2 (red), MAP2 (gray) and DAPI (blue) immunofluorescence in primary human cortical neurons at 21 days in vitro (DIV). Insets show PCBP2 in the nucleus and soma (D1) and as puncta along MAP2-positive dendrites (D2, D3); D4 enlarges the boxed region of D2. Scale bars: D1, 10 µm; D2 and D3, 5 µm; D4, 1 µm. (**E**) PCBP2 (red) and PSD-95 (cyan) along a MAP2^+^ dendrite (gray, inverted) in primary human cortical neurons at 21 DIV. The boxed region is enlarged below: the PCBP2 and PSD-95 channels separately, with the dendrite outline drawn from the MAP2 signal (left), and the three channels merged (right). Arrowheads mark PCBP2 puncta apposed to or overlapping PSD-95 puncta. Scale bars, 5 µm (full dendrite) and 1 µm (insets). (**F**) Cumulative distribution of the distance from each PCBP2 punctum to the nearest PSD-95 punctum, pooled over five fields (four single fields and one stitched scan of six tiles; 795 PCBP2 and 1,275 PSD-95 puncta): observed (red) and randomized, i.e. with both sets of puncta placed at random on the same dendrite masks (black; 1,999 placements pooled). Dashed lines, medians: 0.62 µm observed versus 0.85 µm at random. Inset: fraction of PCBP2 puncta within 0.5 µm of a PSD-95 punctum, 41% observed versus 26% at random (***, p < 0.001, permutation). (**G**) UV-crosslinked RNA immunoprecipitation (RIP) from synaptosomes. Intact mouse cortical synaptosomes in suspension were crosslinked at 254 nm, fixing protein–RNA contacts. PCBP2 was immunoprecipitated with an anti-PCBP2 antibody on magnetic beads, protein was digested with proteinase K (PK), and the released transcripts were reverse transcribed and quantified by qPCR (**Methods**). (**H**) Recovery of each assayed transcript in the PCBP2 immunoprecipitate, as log_2_ enrichment over the unbound fraction (Cq(unbound) − Cq(RIP)), against the number of predicted PCBP2 sites across the whole transcript. Red, six M01 transcripts; gray, six transcripts outside M01. Every M01 transcript was recovered more efficiently than every non-M01 transcript (median 43-fold versus 5.9-fold; Wilcoxon p = 0.002). Recovery scaled with site number (Spearman ρ = 0.99, p = 4 × 10^−9^; partial ρ = 0.97 with transcript length held constant). Shown is one immunoprecipitation on synaptosomes pooled from four mouse neocortices.

Of 869 RBP × module tests in RNA Bind-n-Seq, four were sufficiently strong to pass FDR correction for multiple hypothesis testing. Two involved motifs on M01 transcripts for poly(rC)-binding proteins: PCBP2 (1.68-fold, q = 0.0009) and PCBP4 (1.38-fold, q = 0.047). Motifs for THUMPD1 were also enriched in M01 (1.66-fold, q = 0.0044), and motifs for RBFOX2 in M02 (1.38-fold, q = 0.028; **Figure S6A**, **Table S5**). In RNAcompete, three of 836 tests were significant: PCBP2 in M01 (1.64-fold, q = 0.0024), HNRNPLL in M02 (1.67-fold, q = 0.028), and RBMS3 in M04 (1.76-fold, q = 0.033). Enrichment of PCBP2 motifs in M01 was the only RBP–module association independently significant in both datasets (**Figure 5B**, **Figure S6A**, **Table S5**). This enrichment was distributed across the module rather than driven by a small subset of M01 transcripts: in RNA Bind-n-Seq, 58% of M01 3′ UTRs (21 of 36) carried more PCBP2 sites than their length predicted, compared with 36% of background transcripts (p = 0.004, **Figure 5C**); in RNAcompete, 64% (23 of 36) compared with 37% (p = 0.001; **Methods**). PCBP2 recognizes runs of cytosines^81,84^. Most C-run k-mers from both assays were enriched in M01 3′ UTRs, and the more abundant motifs (CCCCCA, GCCCCC, CCCCCC) were about twice as frequent in M01 as in the background (**Figure S6B**, **Table S5**).

PCBP2 (hnRNP E2) is well known for ubiquitous roles in mRNA stability, splicing and translational control^84–86^, and as a cytosolic iron chaperone^87^. The *PCBP2* gene itself is under strong purifying selection in humans: protein-truncating variants are nearly absent from the general population (1 observed among 730,947 exomes vs. 34 expected, o/e = 0.03, LOEUF = 0.14; pLI = 1.0; gnomAD v4.0^77^), and missense variants are also depleted (137 observed vs. 388 expected; o/e = 0.35). De novo variants in PCBP2 are enriched in individuals with developmental disorders^76^ (8 de novo variants among 31,058 trios: four missense, three frameshift and one stop-gained; DeNovoWEST p = 1.1 × 10^−6^). In the brain, PCBP2 protein has been found to co-deposit with TDP-43 in the dystrophic neurites of frontal cortex and in neuronal inclusions of the dentate gyrus in post-mortem specimens from patients with the C pathological subtype of frontotemporal lobar degeneration with TDP-43 pathology (FTLD-TDP)^88,89^, and in one of the two studies also the A subtype^89^. However, whether PCBP2 is normally present in dendrites or near synapses is not, to our knowledge, established.

### PCBP2 localizes near postsynaptic sites and preferentially binds M01 transcripts

To evaluate whether PCBP2 localizes near synapses, we performed immunofluorescence in primary human cortical neurons cultured in vitro for 21 days. PCBP2 was detected in nuclear foci, in the soma, and in discrete puncta distributed along MAP2-positive dendrites (**Figure 5D**). Since the M01 module is enriched for transcripts encoding PSD scaffolds, we co-stained for the canonical marker PSD-95 as a reference for postsynaptic sites (**Figure 5E**), and measured, within dendrites, how far each PCBP2 punctum lay from its nearest PSD-95 punctum (795 PCBP2 puncta and 1,275 PSD-95 puncta detected across five imaging fields, **Methods**). We compared these distances with a null distribution obtained by placing both sets of puncta at random on the same dendrites (1,999 randomizations). The median PCBP2-to-PSD-95 distance was 0.62 µm, 28% shorter than the 0.85 µm in the randomized control (p = 0.0005). Of all PCBP2 puncta, 41% lay within 0.5 µm of a PSD-95 punctum, against 26% after randomization (p = 0.0005), and 22% lay within 0.3 µm, against 12% after randomization (p = 0.0005; **Figure 5F**, **Methods**). While these distances cannot resolve the synaptic residence of PCBP2 puncta, they indicate that a dendritic pool of PCBP2 is preferentially positioned near postsynaptic sites.

To test whether PCBP2 binds M01 transcripts at synapses, we UV-crosslinked (254 nm) a suspension of intact cortical synaptosomes to fix native RNA-protein contacts. PCBP2 was then immunoprecipitated, and co-purifying transcripts were quantified by qPCR (**Figure 5G**). A parallel negative control IgG immunoprecipitation recovered no measurable RNA, as expected (not plotted, **Methods**). In the PCBP2 RNA-immunoprecipitated (RIP) fraction, compared to the unbound fraction, we assayed six module M01 transcripts (*Shank1, Jph4, Slc12a5, Ank3, Syne1* and *Spock1*), five abundant synaptic transcripts outside M01 (*Syt1, Gap43, Gria3, Camk4, Grm5*), and the ribosomal-protein transcript *Rps18* as an additional negative control.

The M01 transcripts carried substantially more PCBP2 sites than the non-M01 transcripts in this panel (median 27 versus 6 sites per transcript). Consistent with this, every M01 transcript was recovered more efficiently than any of the six non-M01 transcripts (median 43-fold versus 5.9-fold over the unbound fraction; Wilcoxon p = 0.002; **Methods**). Across the full panel, RIP enrichment closely tracked the number of predicted PCBP2 sites (Spearman ρ = 0.99, p = 4 × 10^−9^; **Figure 5H**), and this association remained strong after controlling for transcript length (partial ρ = 0.97, p = 3.8 × 10^−7^; **Methods**). *Shank1* transcripts, which contain the largest number of predicted PCBP2 motifs (94), were also the most strongly enriched in the PCBP2-RIP fraction: 330-fold over the unbound fraction (56 times the median non-M01 transcript). Thus PCBP2, whose motifs are enriched in M01 3′ UTRs in two independent in vitro binding datasets, localizes to dendrites, lies near postsynaptic sites, and binds M01 transcripts in synaptosomes in proportion to the number of motifs they carry.

## Discussion

Neurons compartmentalize their RNA at every scale studied: between soma and neurites^16,17,31,33,34^, along dendrites^90^, between dendrites and spines^35^, and even across synapse types^31,36–38^. While we now know that thousands of mRNAs localize to synapses^19,31,32^, how transcripts encoding particular proteins are apportioned among individual synapses has remained unknown. Colocalizing mRNAs for components of the same complex or pathway could in principle facilitate their coordinated local synthesis^21,91,92^, particularly when new proteins are needed soon after stimulation to stabilize changes in synaptic strength^7–9^. Yet the degree to which functionally related mRNAs preferentially occur together at individual synapses has been unclear.

The “sushi-belt” model describes dendritic RNA transport as a circulating conveyor from which activated synapses capture transcripts as they pass^50^. In practice, however, mRNAs are scarce in dendrites relative to the number of synapses they serve^53^, and individual RNA granules can visit several synapses in succession without anchoring stably at any one of them^51^. Individual transcripts can dock at spine bases^93^, but evidence for local reservoirs is lacking. Given these constraints, a specific pair of transcripts would rarely reach the same synapse within a short time frame by chance alone. Recurring combinations of transcripts at individual synapses, beyond what their abundances predict, would indicate that transport along the conveyor is, to some degree, structured, with certain transcripts tending to be available together at the same synapses.

Our analysis of more than half a million individual synaptosomes captured in droplets revealed over a hundred thousand pairs of transcripts that co-occurred in the same synaptosomes more often than expected by chance, reproducibly across samples and in both mouse and human. Transcript pairs that significantly co-occurred in synaptosomes also preferentially colocalized among ribosome-associated transcripts in the neuropil, in both neocortex and hippocampus (**Figure 2**), extending the association to intact tissue, to mRNAs engaged with translational machinery, and to another brain region. Combining these RNA recurrences into a network allowed us to identify clusters of transcripts that tend to co-occur with each other and with shared sets of partners across individual synapses (**Figure 3**, **Table 1**). Twelve such clusters (“modules”) grouped transcripts whose encoded proteins were enriched for shared functions and known interactions. Some contained several subunits of one complex, such as the NMDA receptor (GluN2A and GluN2B; M09), or proteins of one organelle, such as the synaptic vesicle proteins synaptotagmin-1, Rab3A and synaptophysin (M12); others held the catalytic and regulatory subunits of the same enzyme, as for calcineurin (M09). Of note, three modules (M01–M03) were enriched for components of the postsynaptic density (PSD), the spine substructure whose scaffolding proteins are remodeled in the protein synthesis-dependent phase of long-term potentiation^6^. This suggests that the mRNAs for several PSD components do not distribute to synapses independently, but according to shared co-occurrence patterns. Interestingly, M01 grouped transcripts for PSD scaffolds (such as SHANK1 and IRSp53) with those for ion pumps and transporters (Na^+^/K^+^-ATPase β1, KCC2, SERCA2), linking two functional groups through a shared pattern of RNA co-occurrence.

As in gene co-expression network analysis^94^, in which genes are grouped by how closely their expression covaries across many cells, tissues, or samples, each module captures co-occurrence patterns across many synaptosomes, and only a subset of its transcripts may be found in any one synaptosome. Functional relationships among module genes thus emerged as a property of their grouping. Such groupings may also bear on how genetic risk converges on synaptic dysfunction: we found that the burden of rare damaging variants in schizophrenia, epilepsy, and developmental disorders was not distributed uniformly across the localized transcriptome, but was enriched in some modules (M01, M09, and M11; **Figure 4**), relative to genes encoding other synaptically localized mRNAs. This result suggests that co-occurrence modules delineate subsets of the localized transcriptome through which variants in different genes may converge on shared synaptic deficits.

Transcripts sharing a module need not necessarily be transported to synapses together. Co-packaging of functionally related gene transcripts has been reported in neurites (CaMKIIα, neurogranin and Arc mRNAs in dendrites^95^, and LaminB2 and Bclw mRNAs in axons^96^), but for the most part, dendritic mRNAs appear to travel in distinct particles^26,97^. Rather, the shared RNA colocalization patterns of module transcripts suggest that some sets of mRNAs might share properties that bias, if only slightly, the way they travel to synapses, how long they linger near any given one, or how readily they can be captured. However, even slight biases may contribute to raising co-occurrence above the chance level set by independent trafficking, thereby generating a heterogeneous landscape in which some synapses are better positioned than others to carry out coordinated local synthesis.

One possible way to achieve that is via common cis-acting elements favoring interaction with the same RNA-binding protein (RBP)^95,98,99^. Proximity mapping of RNAs in neurites of cultured rat neurons supports this view: mRNAs that colocalized more often than expected by chance tended to share a 3′ UTR motif for the same RBP^100^. Consistent with shared RBP recognition, transcripts of the M01 module were enriched for C-rich 3′ UTR motifs recognized by the poly(rC)-binding protein PCBP2, a multifunctional regulator of mRNA stability and translation^84^ that, to our knowledge, has not been described at synapses. In humans, *PCBP2* is among the 1% of genes most intolerant of loss-of-function variation^77^, and carries an excess of de novo variants in neurodevelopmental disorders^76^. We find that PCBP2 localizes along dendrites, lies close to PSD-95 puncta, and preferentially binds M01 transcripts in synaptosomes (**Figure 5**). Whether PCBP2 influences the colocalization or translation of M01 transcripts at the same synapses remains to be tested. One possibility is that PCBP2 recognition could organize synaptic M01 transcripts akin to other multivalent post-transcriptional RNA regulons^22^, such as AU-rich element regulation in immune cells^101^, G-quadruplex recognition by FMRP in neurons^102^, or GU-rich heptamer binding by SFPQ in sensory axons^96^, in which a single regulatory event can modulate the fate of an entire set of functionally related mRNAs.

### Limitations of this study

There are an estimated 150 million synapses per cubic millimeter of human neocortex^103^, and the roughly half a million synaptosomes sampled in this study (about 370,000 mouse and 135,000 human) represent a minute fraction of that total. This limited sampling constrains our power to detect rare RNA–RNA colocalizations and may bias the inferred network structure toward more abundant transcripts. Synaptosomes were not sorted by neuron type, limiting our ability to infer cell-type–specific co-occurrence patterns. Droplet-based libraries are sparse, and droplets may encapsulate more than one synaptosome, limiting resolution. Synaptosome preparations, particularly from frozen human tissue, risk disrupting fine synaptic architecture and admitting extrasynaptic contaminants. Gliosomes may co-sediment with synaptosomes^104,105^, and perisynaptic astrocytic processes may be retained as part of the tripartite synapse^106^; we did not measure their contribution directly, but estimated prevalence of non-neuronal transcripts in the data based on their predicted cell type of origin (using data from the Allen Brain Cell Atlas): astrocyte-specific transcripts make up only 2% of the mouse network and 3% of the human network (**Tables S2** and **S3**, **Figures S2E** and **S4**, **Methods**). We focused validation on transcripts of neuronal origin. Co-occurrence analyses are inherently correlative and do not establish whether proximate RNAs are co-transported or co-translated, nor whether their colocalization facilitates the functional interactions of their protein products. RIBOmap provides an independent in situ test of colocalization among ribosome-associated transcripts in intact neuropil, although only for genes on its panel and without a synaptic marker, so colocalization is measured in neurites at large rather than at identified synapses. These measurements establish local ribosome association, which is a proxy but not a direct measure of active translation. The human dataset is smaller than the mouse dataset and derives from a different cortical region (dorsal anterior cingulate cortex, BA32, versus dorsolateral neocortex in mouse), so pairs called in only one species should not be interpreted primarily as species differences. Only a subset of synaptic RNAs fell into functionally enriched modules in our analysis. This in part reflects stringent criteria used to select modules, but even within selected modules, not all transcripts were functionally related, suggesting that other factors may contribute to mRNA grouping. Future perturbation studies are needed to establish whether PCBP2 binding contributes to the spatial co-organization and coordinated local translation of its transcript targets in the M01 module.

## Author contributions

Conceptualization, M.F. and S.A.M.; methodology, M.F., M.G.S., N.K. and S.G.; investigation, M.F., M.G.S., N.K., S.G., W.-S.L., E.G., L.C. and H.D.R.; formal analysis, M.F., M.G.S.; visualization and data curation, M.F.; resources, S.G., J.H., X.W. and S.B.; writing – original draft, M.F.; writing – review & editing, M.F. and S.A.M.; supervision, S.A.M. and M.F.; funding acquisition, S.A.M.

## Resource availability

### Lead contact

Further information and requests for resources and reagents should be directed to and will be fulfilled by the lead contacts, Marta Florio and Steven A. McCarroll.

### Materials availability

This study did not generate new unique reagents.

### Data and code availability

Raw and processed data have been deposited in the NIH Neuroscience Multi-omic Archive (NeMO; https://nemoarchive.org) under accession **nemo:dat-uu2ub7m**. The deposition includes both open-access and controlled-access components. Data that are potentially individually identifying (e.g., sequencing reads containing allelic information) are in the controlled-access tier; all other data are openly available.

**Open-access components** include count matrices (gene-by-cell UMI counts in H5 format) and processed analysis files. The count matrices are also available on Zenodo (https://zenodo.org/records/17859778).

**Controlled-access components** include raw sequencing reads (FASTQ) and alignment files (BAM).

Synaptic RNA–RNA colocalizations can be queried using an interactive web interface that we created (https://synseq-mccarrolllab.shinyapps.io/proxSyn/).

This paper also analyzes existing, publicly available data: the RIBOmap spatial translation dataset of Zeng et al.^69^, the Allen Brain Cell Atlas^68^, the SCHEMA (releases 1^71^ and 2^72^), Epi25^73^, BipEx 2.0^74^, autism^75^ and DD/ID^76^ exome-sequencing results, gnomAD (v4.0^77^ and v2.1.1^107^), ENCODE RNA Bind-n-Seq^81^, CISBP-RNA (RNAcompete)^82,83^, STRING v12.5^70^, SynGO^2^ and the MGI homology report^108^. Sources and analysis details are given in the Methods.

All original analysis code used in this study and any additional information required to reanalyze the data reported is available from the corresponding authors upon request.

## Declaration of generative AI and AI-assisted technologies in the manuscript preparation process

During the preparation of this work, the authors used Anthropic’s Claude (Fable 5.1 and 5.2) for proofreading of the manuscript text and for formatting. Its use in data analysis is described in the Methods. After using this tool, the authors reviewed the content as needed and take full responsibility for the content of the publication.

## Acknowledgments

We thank the NIH NeuroBioBank for providing tissue for this project. We are grateful to the donors and their families, whose contributions of brain tissue made this work possible. We thank Prof. Stirling Churchman and Dr. Katja G. Hansen for generously sharing expertise and reagents. We also thank Dr. Paula Montero Llopis and the MicRoN core at Harvard Medical School for assistance with confocal microscopy; the Animal Care Facility at the Veritas Science Center at Harvard Medical School for support with animal husbandry; and Maria Ericsson, Margaret Coughlin, and Anja Nordstrom of the HMS Electron Microscopy Facility for expert imaging and consultation. We are grateful to Prof. Gord Fishell, Dr. Kris Dickson, Dr. Bruce Wang, Dr. Yong Hoon Kim, and Dr. P. K. Reardon for insightful input during the project and critical feedback on this manuscript; Kiku Ichihara, Curtis Mello, and Liv Spina for managerial assistance; Alec Wysoker, Jim Nemesh, and Melissa Goldman for support with software, data storage, and deposition; and all members of the McCarroll Lab for helpful discussions. This work was supported by the Stanley Center for Psychiatric Research at the Broad Institute of MIT and Harvard.

## Methods

### Experimental models and subject details

#### Mice

All animal procedures were approved by the Harvard Medical School Institutional Animal Care and Use Committee (IACUC; protocol number IS00000055-9) and conducted in accordance with NIH guidelines for the care and use of laboratory animals. Mice were housed in the Veritas Science Center (VSC) at Harvard Medical School in a temperature- and humidity-controlled specific-pathogen-free barrier facility, in individually ventilated cages, with a 12-hour light/dark cycle and ad libitum access to food and water.

All experiments were performed on female C57BL/6J mice (Jackson Laboratory, Stock No. 000664), aged 9–12 weeks. Animals were deeply anesthetized with isoflurane and euthanized by decapitation.

#### Post-mortem human brain tissue

Post-mortem brain tissue was obtained from the Harvard Brain Tissue Resource Center / NIH NeuroBioBank (HBTRC/NBB), which recruits donors across the United States through a community-based process. Informed consent was obtained from each donor’s legal next-of-kin under protocols approved by the Mass General Brigham Institutional Review Board. Tissue collection adhered to the United States Uniform Anatomical Gift Act (2006) and all applicable state and federal regulations. Research on de-identified post-mortem specimens does not constitute human-subjects research under 45 CFR 46 and did not require IRB review. Donor age, sex and post-mortem interval are reported in Table S6.

#### Primary human neurons

Primary human cortical neurons were purchased from *ScienCell Research Laboratories* (Cat. #1520, Lot #33223) and cryopreserved in liquid nitrogen on arrival. According to the vendor, these cells are immunopositive for MAP2, neurofilament, and βIII-tubulin, and tested negative for HIV-1, HBV, HCV, mycoplasma, bacteria, yeast, and fungi. These are primary cells, not a cell line, so the ICLAC register of misidentified cell lines does not apply, and no further authentication was performed. The sex of the donor of these cells is not known.

### Experimental procedures

#### Brain tissue dissection

##### Mouse

Brains were dissected under a stereomicroscope on silicone-coated Petri dishes in ice-cold PBS. For dorsolateral neocortex (sampled for droplet RNA-seq and RNA immunoprecipitation), the meninges, olfactory bulbs, hippocampal formation, striatum and underlying white matter were removed, and the neocortex of both hemispheres was collected. The sample comprised frontal, motor, somatosensory, auditory and visual cortex, together with lateral orbital cortex and temporal association areas. Of the medial wall, only the dorsal parts of anterior cingulate and retrosplenial cortex were retained; prelimbic, infralimbic and medial retrosplenial cortex were excluded. Also excluded were allocortex (piriform cortex) and the periallocortical belt along the rhinal fissure (entorhinal, perirhinal, ectorhinal and insular cortex), as well as the claustrum and amygdala. Hippocampi, used for electron microscopy (**Figures 1B** and **S1B**), were dissected by separating the hemispheres along the midline, removing the thalamus and midbrain, and rolling out each hippocampus free of choroid plexus and fimbria. Tissue was processed immediately for subcellular fractionation (see below).

##### Human

Frozen human dorsal anterior cingulate cortex (BA32, sampled for droplet RNA-seq and electron microscopy) or primary visual cortex (BA17, sampled for western blot analysis) tissue was retrieved from archival storage at –80 °C and cut using a scalpel on a glass dissection stage pre-chilled to –20 °C. White matter, if clearly visible, was removed. Tissue was processed immediately for subcellular fractionation (see below).

#### Neuron culture

##### Thawing and plating

Neurons were thawed in a 37 °C water bath for ∼1 minute, until a small ice crystal remained. The entire vial contents were transferred into pre-warmed Neuronal Medium (ScienCell, #1521) supplemented with 1% Neuronal Growth Supplement (ScienCell, #1562), 1% fetal bovine serum (FBS, ScienCell, #0010), and 1% penicillin/streptomycin (ScienCell, #0503). Neurons were plated onto sterile 12 mm glass coverslips pre-coated with poly-L-lysine (Neuvitro, #GG-12-PLL) in 24-well plates at a density of ∼35,000 cells per coverslip.

##### Cell culture

Neurons were maintained for up to 21 days in vitro (DIV) at 37 °C, 5% CO_2_, without passaging. A full medium change was performed 24 hours after plating, followed by half-medium changes every 3–4 days.

#### Fixation and storage

At DIV 21, neurons were fixed directly on coverslips in 4% paraformaldehyde (PFA; Electron Microscopy Sciences, #15710) prepared in a cytoskeleton-preserving buffer (10 mM MES, 138 mM KCl, 3 mM MgCl_2_, 2 mM EGTA, and 320 mM sucrose, pH 6.1) at 37 °C for 20 minutes, then quenched in 0.1 M glycine in PBS for 20 minutes at room temperature. Coverslips were then transferred to 70% ethanol and stored at –20 °C until use.

### Cell fractionation and isolation of synaptosomes, cytosol, and nuclei

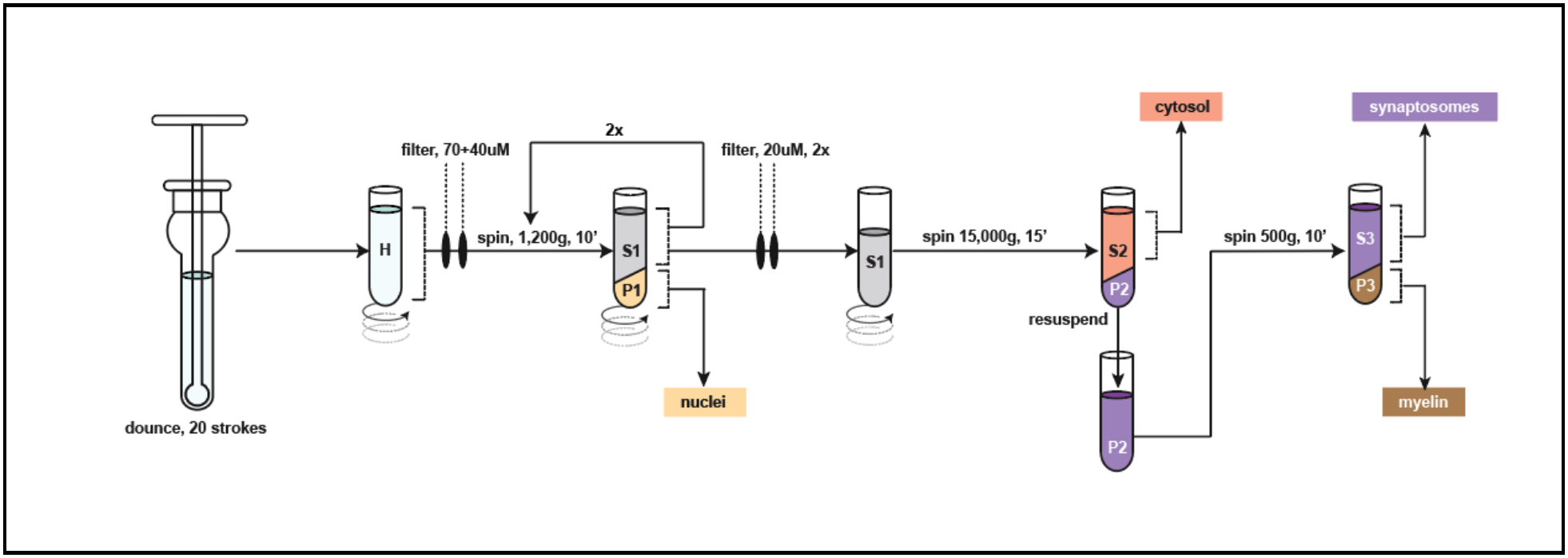

Freshly dissected mouse dorsolateral neocortex or hippocampus was transferred into pre-weighed tubes containing 300 µL of ice-cold 3% PBSA [phosphate-buffered saline (1X PBS) supplemented with 3% bovine serum albumin (BSA); Miltenyi Biotec, #130091376] and a cocktail of inhibitors: 1:200 RNase inhibitor (Lucigen NxGen, #30281), 1:100 protease inhibitor cocktail (Thermo Fisher, #78430), 1:100 phosphatase inhibitor (Thermo Fisher, #78420), and 5 mM EDTA, pH 8.0 (Thermo Fisher, #15575020). After recording tissue mass (typically 150 mg), tubes were briefly pulse-centrifuged, the supernatant removed, and replaced with 1 mL of ice-cold Synaptic Protein Extraction Reagent (Syn-PER; Thermo Fisher, #87793) supplemented with the same inhibitor cocktail.

In three preparations, equal masses (∼100 mg) of human BA32 and mouse neocortex were pooled before homogenization to minimize batch effects (H_s1r1/M_s1r1, H_s1r2/M_s1r2, H_s2r1/M_s2r1).

After equilibrating for ∼1 minute, tissue and buffer were transferred to a tight-fitting 2 mL glass Dounce homogenizer (Wheaton) pre-chilled and preloaded with an additional 1 mL of ice-cold Syn-PER + inhibitors (final volume: 2 mL), and homogenized on ice using 20 slow, consistent strokes over the course of ∼10 minutes. The homogenate was filtered by gravity sequentially through 70 µm and 40 µm nylon mesh cell strainers (Corning, #352350 and #352340), each chilled and pre-wetted with 1% PBSA (PBS, 1% BSA plus inhibitors), until flow-through ceased.

Filtered homogenates were centrifuged at 1,200 × g for 10 minutes at 4 °C in a swinging-bucket centrifuge (Eppendorf 5810R) to separate nuclei (P1 pellet) from synaptosome-enriched supernatants (S1). Mouse nuclei pellets (P1) were resuspended in 500 µL of 1% PBSA, filtered through a 40 µm strainer, and placed on ice for later counting. Human nuclei pellets (P1) were processed for myelin removal as described below. To further deplete the synaptosomal fraction of nuclear contaminants and large cellular debris, S1 was centrifuged again at 1,200 × g for 10 minutes at 4 °C, yielding a clarified supernatant (S1b) and a second pellet (P1b), which was discarded. S1b was passed twice through pre-wetted 20 µm strainers (Pluriselect, #43-10020), then centrifuged at 15,000 × g for 15 minutes at 4 °C to pellet synaptosomes (P2), while the resulting supernatant (S2), containing the cytosolic fraction, was either filtered through a 40 µm strainer and placed on ice for later processing, or discarded.

To normalize sample input across experiments, 1% PBSA (plus inhibitors) was added to P2 based on the recorded tissue mass to achieve a final dilution equivalent to 200 mg tissue per mL of buffer (e.g., 150 mg of tissue in 0.75 mL, 1 mL × 150 mg/200 mg). The P2 pellet was then gently dislodged and thoroughly resuspended using a P1000 pipette. To remove myelin and aggregates, the resuspended synaptosome solution was centrifuged at 500 × g for 10 minutes at 4 °C. The resulting clear supernatant (S3), enriched for synaptosomes, was transferred to a 1.5 mL low-binding tube pre-coated with 1% PBSA and used for downstream applications.

#### Myelin removal from human nuclei

Human nuclear pellets (P1) were further purified with OptiPrep Density Gradient Medium (60% iodixanol in water; Sigma-Aldrich, #D1556) following manufacturer instructions. Briefly, nuclei were resuspended in freshly prepared G30 buffer [a mixture of OptiPrep 60% (G60), GD buffer (25 mM Tricine, 15 mM KCl, 3 mM MgCl_2_, pH 7.8) and GH buffer (8.5% sucrose, 4 mM Tricine, 2.5 mM KCl, 0.5 mM MgCl_2_, pH 7.8)], and underlaid to form a density cushion. Samples were centrifuged at 8,000 × g for 10 minutes at 4 °C in a swinging-bucket rotor. The resulting nuclear pellet was washed in 3% PBSA (PBS, 3% BSA, plus RNase inhibitor), re-pelleted (500 × g, 5 min, 4 °C), and filtered through a 40 µm strainer. Final nuclei suspensions were counted by hemocytometry following Hoechst staining and used immediately for downstream applications.

### Fluorescence-activated nuclei sorting (FANS)

For western blot analysis (see below), neuronal nuclei were purified by FANS, as follows. Nuclear pellets were resuspended in 1 mL of 1% PBSA (PBS, 1% BSA) and incubated overnight at 4 °C with an Alexa Fluor 488-conjugated anti-NeuN antibody (clone A60; Merck Millipore, #MAB377X; 1:1,000). The following day, nuclei were pelleted (500 × g, 5 min, 4 °C), washed once in cold PBSA, pelleted again, and resuspended in 1 mL PBSA containing ER-Tracker Red (Thermo Scientific, E34250; 0.5 µM) to label residual endoplasmic reticulum. After incubation at room temperature for 15 min, nuclei were washed again, stained with DAPI (0.5 µg/mL in PBS), filtered through a 35 µm strainer cap (Falcon, #352235), and sorted on a BD FACSAria. Single DAPI-positive events were gated and neuronal nuclei were collected as NeuN-high and ER-Tracker low-medium, excluding ER-Tracker-high events that carry adherent cytoplasm and autofluorescence.

### Western blotting

Synaptosomal (S3), cytosolic (S2) and nuclear (P1) fractions from mouse neocortex were prepared as described above, and synaptosomes were pelleted at 15,000 × g for 15 min at 4 °C prior to lysis. From human primary visual cortex (BA17), synaptosomal (S3) pellets and FANS-sorted NeuN+ nuclei (described above) were used.

Nuclear (P1) and synaptosomal (S3) pellets were resuspended in 50–100 µL RIPA buffer (150 mM NaCl, 1% NP-40, 0.5% sodium deoxycholate, 50 mM Tris-HCl, pH 7.4) supplemented with 1% SDS. The cytosolic fraction (S2) was mixed with an equal volume of 2× RIPA buffer (300 mM NaCl, 2% NP-40, 1% sodium deoxycholate, 100 mM Tris-HCl, pH 7.4) supplemented with 2% SDS. Lysates were sonicated (10 cycles of 30 s on/30 s off, 70% output; Qsonica Q800R) and clarified by centrifugation (16,000 × g, 10 min, 4 °C), and supernatants were transferred to new tubes. Protein concentration was determined with the Pierce BCA Protein Assay Kit (Thermo Fisher Scientific, #23225). Equal amounts of protein were mixed with NuPAGE LDS Sample Buffer (Invitrogen, #NP0007) and NuPAGE Sample Reducing Agent (Invitrogen, #NP0004), heated at 95 °C for 10 min, and cooled to room temperature. Samples were resolved on NuPAGE 4–12% Bis-Tris gels in MES SDS running buffer (Invitrogen, #NP0002) alongside a molecular-weight ladder and transferred to 0.2-µm nitrocellulose membranes in Tris–glycine transfer buffer at 120 V for 2 h 40 min. Total protein was stained with Revert 700 Total Protein Stain (LI-COR, P/N 926-11010) according to the manufacturer’s instructions. Membranes were blocked in 5% skim milk in TBST for 30–60 min and incubated overnight at 4 °C with primary antibodies. After four 10-min washes in TBST, membranes were incubated with secondary antibodies in 3% BSA in TBST (HRP-conjugated for mouse fractions; IRDye 800CW-conjugated for human fractions) for 1 h at room temperature or overnight at 4 °C, then washed four more times for 10 min in TBST. Antibodies and dilutions are listed in the table below. HRP blots were developed with ECL detection reagent (Cytiva, #RPN2236) and imaged on a ChemiDoc MP (Bio-Rad); fluorescent blots were imaged on an Odyssey Fc (LI-COR).

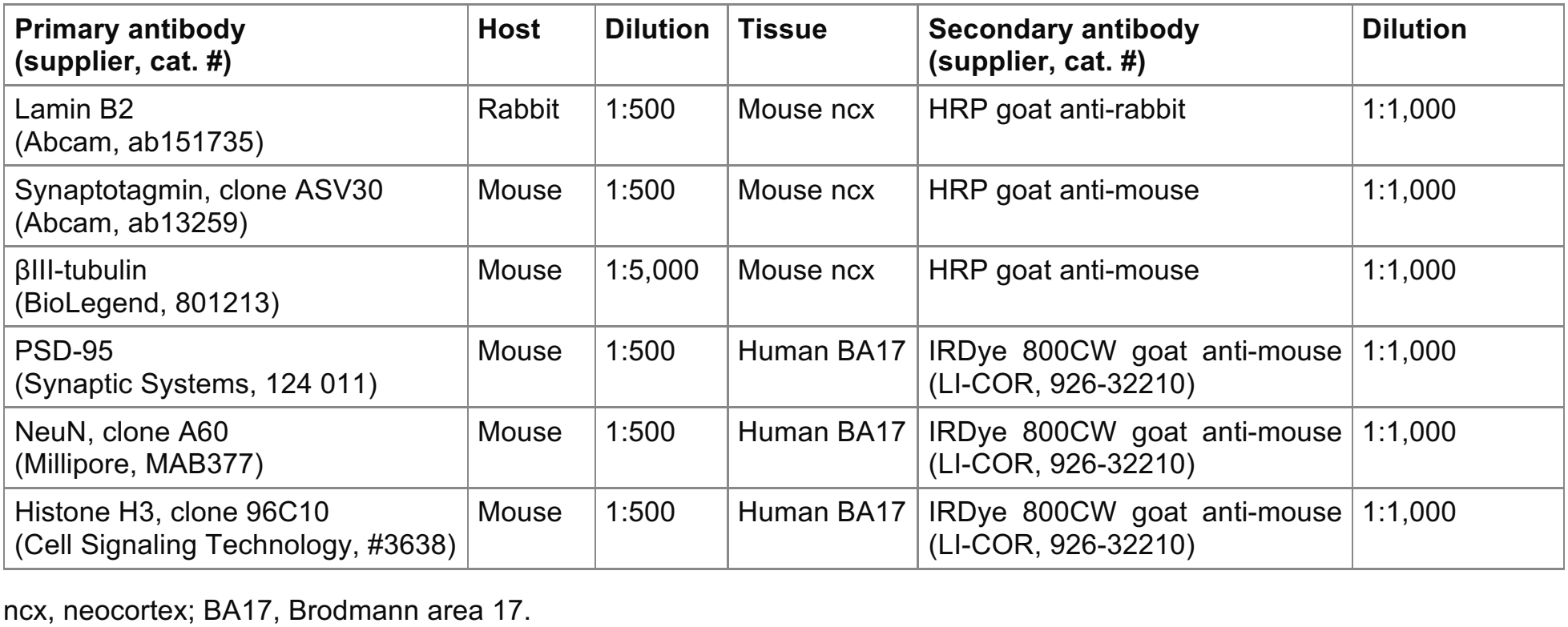

### Electron microscopy

Electron microscopy was performed at the HMS Electron Microscopy Facility, following the facility’s protocol. Synaptosomes from fresh mouse hippocampus and from frozen post-mortem human BA32 were isolated as described above. P2 pellets were fixed overnight at 4 °C, submerged under 1 mL of fixative (2.5% glutaraldehyde, 1.25% paraformaldehyde and 0.03% picric acid in 0.1 M sodium cacodylate buffer, pH 7.4). Pellets were washed in 0.1 M cacodylate buffer, post-fixed for 1 h with 1% osmium tetroxide with 1.5% potassium ferrocyanide, washed twice in water and once in maleate buffer (MB), incubated for 1 h in 1% uranyl acetate in MB, washed twice in nuclease-free water and dehydrated in graded ethanol (50%, 70%, 90%, 10 minutes each; 100%, 2 × 10 minutes). Samples were placed in propylene oxide for 1 h, infiltrated overnight in a 1:1 mixture of propylene oxide and TAAB Epon resin (TAAB Laboratories Equipment Ltd), then embedded in TAAB Epon and polymerized at 60 °C for 48 h.

Ultrathin sections (∼60 nm) were cut on a Reichert Ultracut S ultramicrotome, collected on copper grids, stained with lead citrate and examined on a JEOL 1200EX transmission electron microscope or a Tecnai G^2^ Spirit BioTWIN (FEI). Images were recorded with an AMT 2k CCD camera.

### Immunofluorescence

#### Neurons plated on coverslips

Coverslips stored in 70% ethanol were rehydrated in PBS and permeabilized in PBSTx (PBS + 0.1% Triton X-100) for 20 minutes at room temperature. Blocking was in PBSTx with 3% BSA for 30 minutes at room temperature. Coverslips were incubated overnight at 4 °C with primary antibodies (see table below) diluted in blocking buffer, washed three times in blocking buffer (5 minutes each, room temperature), incubated for 30 minutes at room temperature with Alexa Fluor–conjugated secondary antibodies (see table below) 1:1,000 in blocking buffer, washed three times in PBS, and mounted in ProLong Glass Antifade Mountant with NucBlue (Thermo Fisher, #P36983).

#### Synaptosomes captured on glass slides

Mouse synaptosomes (P2 pellets) were isolated as described above and resuspended in 1% PBSA (PBS with 1% BSA) supplemented with RNase inhibitor (1:200, Lucigen NxGen, #30281), protease inhibitor cocktail (1:100, Thermo Fisher, #78430), phosphatase inhibitor cocktail (1:100, Thermo Fisher, #78420), and 5 mM EDTA, pH 8.0 (Thermo Fisher, #15575020), at 200 mg tissue input per mL. Suspensions were diluted 1:10, spotted onto adhesion glass slides (VWR Scientific, #630-0950) as 20 µL droplets and air-dried. Slides were fixed in 4% PFA (Electron Microscopy Sciences, #15710) in PBS for 10 minutes at room temperature and quenched in 0.1 M glycine in PBS for 10 minutes. Slides were washed in PBS, incubated for 3 hours at room temperature with primary antibodies (see table below) in 3% PBSA with inhibitors, washed twice for 5 minutes in the same buffer, incubated for 30 minutes at room temperature with Alexa Fluor–conjugated secondary antibodies (1:1,000 in 3% PBSA), washed twice in PBS and mounted with ProLong Glass Antifade Mountant with NucBlue Stain (Thermo Fisher, #P36983).

| **Primary antibody<br>(supplier, cat. #)** | **Host** | **Dilution** | **Tissue** | **Secondary antibody<br>(supplier, cat. #)** | **Dilution** |
|---|---|---|---|---|---|
| Synaptophysin<br>(Thermo Fisher, MA5-14532) | Rabbit | 1:500 | Mouse synaptosomes<br>(Figure 1C) | Alexa Fluor 647 donkey anti-rabbit<br>(Abcam, ab150075) | 1:1,000 |
| VGLUT1<br>(Synaptic Systems, 135 311) | Mouse | 1:300 | Mouse synaptosomes<br>(Figure 1C) | Alexa Fluor 488 donkey anti-mouse<br>(Abcam, ab150105) | 1:1,000 |
| PSD-95<br>(Abcam, ab12093) | Goat | 1:500 | Mouse synaptosomes<br>(Figure 1C) | Alexa Fluor 555 donkey anti-goat<br>(Thermo Fisher, A-21432) | 1:1,000 |
| PSD-95<br>(Abcam, ab12093) | Goat | 1:500 | Cultured neurons<br>(Figure 5E) | Alexa Fluor 488 donkey anti-goat<br>(Abcam, ab150129) | 1:1,000 |
| MAP2<br>(Abcam, ab5392) | Chicken | 1:5,000 | Cultured neurons<br>(Figure 5D–E) | Alexa Fluor 647 donkey anti-chicken<br>(Thermo Fisher, A78952) | 1:1,000 |
| PCBP2<br>(Abcam, ab184962) | Rabbit | 1:300 | Cultured neurons<br>(Figures 5D–E) | Alexa Fluor 555 donkey anti-rabbit<br>(Abcam, ab150074) | 1:1,000 |

### Confocal microscopy

#### Imaging

Confocal imaging (**Figures 1C** and **5D–F**) was performed on a Zeiss LSM 980 with an Airyscan 2 detector (Carl Zeiss Microscopy) at the MicRoN core, Harvard Medical School, with a Plan-Apochromat 63×/1.4 NA oil-immersion objective and 1.7× digital zoom, giving a pixel size of 35.3 nm and 78 × 78 µm fields of 2,221 × 2,221 pixels. Single optical sections were acquired in Airyscan SR mode, in which the 32-channel GaAsP detector array is processed by pixel reassignment and Wiener filtering (Airyscan processing, 2D, automatic filter strength, ZEN blue 3.7). Channels were acquired sequentially, frame by frame, with 405, 488, 561 and 639 nm excitation, 3.7 µs pixel dwell, 2× line averaging and 16-bit depth. Acquisition settings were kept identical across fields.

#### Image processing

Airyscan-processed images were analyzed using Fiji (ImageJ v.2.16). For display, channels were assigned colors and linear contrast adjustments were applied uniformly within each panel; no non-linear transformations were applied across samples, and all channels of a panel were processed identically. All quantification (below) was performed on the unadjusted Airyscan output. Quantification of PCBP2–PSD-95 proximity is described below (under *PCBP2–PSD-95 proximity analysis*).

### RNA immunoprecipitation

#### UV crosslinking of synaptosomes in suspension

Neocortices from four mice (∼10 weeks; 600 mg tissue) were pooled and fractionated as described above. The S3 fraction (containing synaptosomes) was brought to 4 mL in cold PBS with inhibitors and split between two wells of a 6-well plate (2 mL per well, lid off). Intact synaptosomes were UV-crosslinked in a Stratalinker 2400 (Stratagene; 254 nm) with two cycles of 150,000 µJ/cm^2^ (300 mJ/cm^2^ total), swirling between cycles, then pooled and pelleted at 15,000 × g for 15 min at 4 °C.

#### Lysis and RNA immunoprecipitation

Pierce Protein A/G Magnetic Beads (Thermo Fisher, #88802) were washed 3× in PBS + 0.05% Tween-20 and once in native lysis buffer (NLB: 50 mM Tris-HCl pH 7.4, 150 mM NaCl, 0.5% NP-40), and antibody–bead conjugates were prepared by incubating 5 µg of anti-PCBP2 antibody (Proteintech, #15070-1-AP) or rabbit IgG isotype control (Thermo Fisher, #02-6102) each with 20 µL beads in 120 µL NLB for > 3 h at 4 °C under slow rotation. Meanwhile, the crosslinked pellet was lysed in 200 µL NLB supplemented with protease inhibitor (1× Halt protease inhibitor cocktail, #78430), RNase inhibitor (SUPERase•In, 0.4 U/µL, #AM2694) and 0.1% SDS (5 min on ice), clarified at 13,000 × g for 10 min at 4 °C, and pre-cleared on 15 µL unconjugated beads in 850 µL NLB with inhibitors for 30 min at 4 °C. Five percent of the cleared lysate was set aside as the RIP input fraction, and the remainder was split equally over the two antibody–bead conjugates and rotated overnight at 4 °C. The next day, the supernatants were kept as the unbound fractions, and beads were washed once in high-salt wash buffer (50 mM Tris-HCl pH 7.4, 300 mM NaCl, 0.1% NP-40) and twice in wash buffer (50 mM Tris-HCl pH 7.4, 150 mM NaCl), 5 min each on a rotator.

#### RNA recovery, reverse transcription and qPCR

Beads and input samples were digested with proteinase K (0.6 mg/mL, 10 mM EDTA, 0.5% SDS) at 55 °C for 45 min, beads were removed on the magnet, and samples were brought to 500 µL in wash buffer. RNA was extracted with TRIzol/chloroform, precipitated with isopropanol and GlycoBlue at –20 °C, washed in 75% ethanol and resuspended in 11 µL RNase-free water; yields were measured with the Qubit RNA HS assay. The IgG control immunoprecipitation recovered no measurable RNA, whereas the PCBP2 immunoprecipitate yielded ∼44 ng. The entire PCBP2 RIP yield, and equal masses of RNA from its reference fractions (unbound, input), were reverse-transcribed with random hexamers and oligo-dT_20_ (SuperScript IV reverse transcriptase, Thermo Fisher, #18090050; 25 °C 10 min, 55 °C 50 min, 80 °C 10 min; 40 µL) and cDNA was diluted 1:20 for qPCR. Reactions (10.5 µL: 5 µL iQ SYBR Green Supermix (Bio-Rad, #1708880), 0.5 µL of 5 µM primer pair, 5 µL diluted cDNA) were run in duplicate on a Bio-Rad CFX real-time PCR system with no-template controls; primer sequences are given in **Table S6**. The reported experiment is a single immunoprecipitation from one pooled preparation. qPCR data analysis is described below (**RNA-binding protein motif analysis; RIP-qPCR analysis**).

### RNA Sequencing (RNA-seq) and preprocessing

#### Preparation of in-droplet RNA-seq libraries

Eleven mouse neocortical synaptosome libraries (from 9 mice) and three human BA32 synaptosome libraries (from two donors) were sequenced and used for the co-occurrence analyses. One nuclear (P1) and one cytosol (S2) library, co-isolated with the S3 synaptosome preparation of library M_s6r1, were used together with that synaptosome library to compare the three fractions (**Figure 1**). A second nuclear library, co-isolated with the S3 synaptosome preparation of library M_s3r1, was pooled with the first to select neuronal transcripts for the in situ validation (**Figures 2D–F**). Libraries were prepared as follows.

##### Synaptosomes

Synaptosome fractions (S3) were diluted at the equivalent concentration of 200 mg tissue per mL in 1% PBSA with inhibitors, then loaded (43.3 µL of suspension, the protocol’s full sample volume) onto a 10x Chromium Next GEM Chip G and processed using the Chromium Single Cell 3′ v3.1 workflow (10x Genomics) with the following modifications: (1) cDNA was amplified for 19 cycles to accommodate the low RNA input; (2) cDNA was eluted in 12 µL EB buffer to increase its concentration; and (3) the full cDNA yield was carried forward to fragmentation.

##### Free RNA

For the free-RNA control library (**Figure 2C**), a matched aliquot of the synaptosome suspension (43.3 µL) was lysed in Buffer RLT (Qiagen) and its RNA purified with the RNeasy Micro Kit (Qiagen, #74004) and resuspended back to 43.3 µL in water before loading, so that the same RNA entered the droplets without its enclosing membranes.

##### Cytosol

Cytosolic fractions (S2), co-isolated with synaptosome and nuclei fractions, were diluted 1:10 in 1% PBSA (with inhibitors) to reduce Syn-PER concentration. A 43.3 µL aliquot was loaded onto 10x and processed using the Chromium Single Cell 3′ v3.1 protocol, with 12 cycles of cDNA amplification.

##### Nuclei

Nuclear pellets (P1) were resuspended in 1% PBSA (with inhibitors), and diluted to 900–1,200 nuclei/µL for a target recovery of 10,000 nuclei. Libraries were prepared according to the standard manufacturer’s protocol, with 11 cycles of cDNA amplification.

#### Sequencing

Final libraries were quantified using a Bioanalyzer High Sensitivity DNA kit (Agilent, #5067-4626) and sequenced on an Illumina NextSeq 500 platform at Harvard Medical School. Nuclei-derived libraries were sequenced using High-Output v2.5 kits (150 cycles) to an average depth of >5 reads per unique molecular identifier (UMI). Synaptosome and cytosol libraries were sequenced using Mid-Output v2.5 kits (150 cycles) to an average depth of >20 reads per UMI.

### Read alignment and RNA expression quantification

#### Alignment

Alignment and preprocessing were performed using the Drop-seq pipeline^54^ (https://github.com/broadinstitute/Drop-seq). Sequencing reads were aligned to mm10 (mouse) or GRCh38 (human) using the STAR aligner^110^, and grouped by droplet barcode to generate droplet-specific profiles. Reads from barnyard libraries generated from mixtures of both human and mouse synaptosomes (H_s1r1/M_s1r1, H_s1r2/M_s1r2, H_s2r1/M_s2r1) were aligned to a combined GRCh38–mm10 reference and split by species.

#### Digital gene expression (DGE) matrices

DGE matrices were built by collapsing unique molecular identifiers (UMIs) per gene (edit distance ≤1). For comparison of gene expression across subcellular fractions (nuclei, cytosol, synaptosomes, one library each), and for all synaptosome libraries used for co-occurrence analysis (11 mouse libraries, including the one above, the free-RNA control library, and 3 human libraries), only reads mapping to annotated exons were used for building DGEs. For comparisons between gene expression in neurons and glia nuclei (two nuclei libraries, including the one above), both exonic and intronic reads were used and ambient RNA was removed from the nuclear library of the fraction experiment with CellBender. Mitochondrial transcripts (genes prefixed with MT- in human or mt- in mouse) were excluded from all DGEs. However, their per-droplet abundance was kept as droplet metadata and used alongside other metrics for filtering (see below).

### Droplet filtering and selection criteria

#### Synaptosome profiles

To distinguish droplets containing synaptosomes from those containing ambient RNA, we applied a two-component Gaussian mixture model to the log-transformed total UMI counts per droplet (including mitochondrially-encoded transcripts), using the *mclust* package in R (G = 2, variable variance; fitted on droplets ≥ 5 UMIs and below the 99.9th percentile of per-droplet UMI counts in that library). The intersection point between the two components was used to define a lower inclusion threshold (**Figures 1D** and **S2B**). Thresholding was performed independently for each library (mean threshold: mouse, 14.4 UMIs ± 3.9 SD; human, 8.3 ± 0.6). For the free-RNA library, which has no synaptosome population, the mixture threshold was replaced by a fixed inclusion threshold of 5 UMIs.

Additional filtering removed droplets with ≥ 10% intronic reads, > 75% mitochondrial reads, > 20% ribosomal reads, > 20% intergenic reads or fewer than 3 detected genes. Droplets with < 6 UMI or ≥ 500 UMIs (excluding mitochondrially-encoded genes) were also excluded (mouse droplets span 6–499 UMIs, human 6–489). This set of filters was applied to both species, and to the free-RNA control library.

Of the droplets above the synaptosome inclusion threshold, 87% of mouse droplets and 85% of human droplets were retained, for a total of 372,419 mouse droplets across 11 libraries (median 28 UMIs per droplet) and 134,719 human droplets across 3 libraries (median 16 UMIs).

#### Cytosol profiles

Droplets with fewer than 100 total UMIs or ≥ 10% intronic reads were excluded. 83,780 profiles were retained.

#### Nuclei profiles

Droplets with < 60% intronic reads were excluded. 9,080 profiles were retained.

### Gene expression analysis

#### Mouse–human orthologs

Mouse and human ortholog genes were matched using the homology report from the Mouse Genome Informatics database (MGI, The Jackson Laboratory; *HOM_MouseHumanSequence.rpt,* release of 21 September 2026, pseudogenes removed). Mouse gene symbols were updated to their current MGI names, and genes annotated as pseudogenes by MGI or by the HUGO Gene Nomenclature Committee were removed. Only one-to-one orthologs were used (16,973 mouse–human gene pairs).

### Differential gene expression across subcellular compartments

This analysis compares the transcriptome of three co-isolated subcellular fractions (nuclei, cytosol and synaptosomes) derived from the same mouse neocortex in a single experiment, each filtered as described above.

Synaptosome-derived droplets (38,403) and cytosol-derived droplets (83,780) were subsampled at random to 9,080 per fraction, to match the size of nuclei-derived droplets. Genes detected in at least 25 droplets across the three fractions were tested (15,353), and this gene set provided the background for SynGO enrichment (see below). Median UMI per droplet differed roughly 50-fold across fractions (cytosol 2,204; nuclei 588; synaptosomes 44). Fraction markers were therefore called with a negative-binomial generalized linear model per gene, with each droplet’s total UMI count as an offset (nUMI_gene ∼ fraction + offset(log total UMI); edgeR^111^), so that the fraction term compares a gene’s share of a droplet’s transcripts. Fold changes (log_2_) were computed from the fitted expression levels with 1 CPM added to each fraction. False discovery rates (FDR) were computed by the Benjamini–Hochberg procedure within each contrast. **Figure 1H** plots this model’s synaptosome-versus-nuclei log_2_ fold changes and FDR for glutamate and GABA receptor subunit transcripts.

A gene was considered a fraction “marker” if it was significantly higher in that fraction compared to both other fractions (FDR < 0.05 and log_2_ fold change > 0.25 in both contrasts; **Table S1**). This gave 4,349 nuclei markers, 1,779 cytosol markers and 1,825 synaptosome markers.

#### Synaptic ontology term enrichment

Enrichment of each marker set for synaptic annotations was computed using SynGO^2^ (release 20231201). Mouse genes were mapped to human 1:1 orthologs as described above; genes without a 1:1 ortholog were excluded, leaving 12,114 of the 15,353 background genes and 2,584 nuclei, 1,663 cytosol and 1,721 synaptosome markers, and each marker set was tested against the background (12,114 genes, as defined above). The three top-level SynGO-curated cellular-component terms (synapse, presynapse, postsynapse), restricted to background genes, were tested with a one-sided Fisher’s exact test. False discovery rates (FDR) were computed by the Benjamini–Hochberg procedure across the nine fraction × term tests (**Figure 1G**).

### RNA co-occurrence analysis

#### Calling co-occurring RNA pairs

RNA co-occurrence analysis was performed independently for each synaptosome library. Digital gene expression (DGE) matrices were binarized, assigning a presence/absence call for each gene in each droplet, and restricted to genes detected in more than 0.01% of the library’s droplets (and more than 5).

All pairwise combinations of expressed transcripts were compiled. For each gene pair, the number of droplets containing gene A (nA), gene B (nB), and both (nAB) was recorded. Every pair co-detected in at least one droplet was tested using the upper tail of the hypergeometric distribution (R base function phyper), with the total number of included droplets serving as the population size, and P-values were corrected across all tested pairs of the library by Benjamini–Hochberg false discovery rate (FDR). For each pair, observed and expected co-occurrence frequencies were calculated, and fold enrichment (o/e FC) was computed as their ratio. A pair was called co-occurring in a library when FDR < 0.01 and o/e FC > 1.6. Applied to the free-RNA control library (35,801 droplets), this procedure called none of 800,089 tested pairs (**Figure 2C**).

To increase robustness in the mouse dataset (11 neocortical libraries; 372,419 droplets), only transcript pairs called in at least two libraries were retained (921,360 pairs called in a single library were not used), whereas to increase yield in the smaller human dataset (3 libraries from BA32; 134,719 droplets), all significant pairs were included. In both datasets, only pairs between genes that each have at least two partners were retained. The final mouse dataset contains 161,565 pairs among 4,343 genes (median 15 partners per gene) and the human dataset 50,018 pairs among 5,474 genes (median 4).

Genes encoding cytosolic ribosomal proteins (prefixed Rpl and Rps in mouse, RPL and RPS in human) were removed from the co-occurrence pairs after calling, as were, in mouse, *Gm42418* and *CT010467.1*, two overlapping non-coding genes annotated on a partial copy of the ribosomal RNA repeat on chromosome 17; their counted reads are 18S ribosomal RNA, primed internally by oligo(dT) at an A-rich stretch.

#### Droplet-size calibration of fold changes

The hypergeometric expectation nA × nB / N treats droplets as equally-sized. However, droplets can vary in the number of transcripts they can carry, and abundant transcripts concentrate in the larger ones, so nA × nB / N understates chance co-encapsulation by a factor that differs between libraries and between pairs within a library. For each pair we therefore computed the co-occurrence expected from droplet size alone, by Monte Carlo simulation under fixed margins: in each library, transcript labels were reassigned across droplet slots at random 100 times, holding each droplet’s number of detected transcripts and each transcript’s number of droplets fixed^57,58^, and the expected co-occurrence of a pair is its mean over the 100 permutations. Among the pairs a library calls, the hypergeometric and the size-aware fold change rank them the same way (Spearman 0.964–0.998 mouse, 0.953–0.997 human). In their calling libraries, 155,054 of the 161,565 mouse pairs (96.0%) and 49,708 of the 50,015 human pairs with a defined size-aware expectation (99.4%; three pairs had none) exceed the size-aware expectation. Pairs were selected with the hypergeometric test and the nominal o/e FC, as described above. **Table S3** reports each pair’s size-aware fold change, observed co-occurrence over the permutation expectation, averaged over the libraries that called the pair (size_corrected_FC).

### Cell-class annotation of network transcripts

Each transcript in the mouse and human co-occurrence networks (4,343 and 5,474 transcripts; **Table S2**) was assigned a cell class of origin from the same Allen Brain Cell Atlas isocortex data^68^. The 15 cell classes were pooled into five groups: neurons (the seven glutamatergic and four GABAergic classes), astrocytes, oligodendrocytes, microglia, and vascular/leptomeningeal cells. For each group, we summed raw transcript counts across all cells and divided by the number of cells (UMIs per cell). Expression was compared per cell (and not per million counts because neurons carry 1.8 to 3.4 times more UMIs per cell than glial and vascular cells, which inflates per-million values in the smaller cells). A transcript was assigned to a group if it was expressed at least twice as highly there as in any other group; otherwise it was scored as broadly expressed across cell classes (n.d.e., not differentially expressed, in Tables S2–S4). Transcripts assigned to neurons were further divided by the same rule into excitatory (the seven glutamatergic classes pooled), inhibitory (the four GABAergic classes pooled), or expressed in both neuron types (**Figure S2E**). Human transcripts took the class of their one-to-one mouse ortholog; those without an ortholog, or whose ortholog was absent from the atlas, were scored as not in atlas. These classes annotate the transcripts and pairs (**Tables S2–S3**) and were not used in any statistical test.

### Pseudo-bulk expression comparison across synaptosome libraries

For each library, gene counts were divided by the library’s total UMIs and converted to counts per million (CPM). For each pair of libraries, log_10_(CPM + 1) values were correlated (Pearson) over genes with at least two significant co-occurrence partners in that species and detected in at least one of the two libraries (4,343 mouse genes; 5,474 human). Ten mouse and two human libraries were compared; the two smallest libraries (M_s2r1, 346 droplets, and H_s2r1, 331 droplets) were left out as underpowered for this analysis. Cross-species comparisons used the one-to-one mouse–human orthologs among such genes in both species (2,784). Median correlations were 0.73 over the 45 mouse–mouse comparisons and 0.60 over the 20 mouse–human comparisons. The two human libraries, replicates of one brain sample, correlated at 0.98.

### Reproducibility of co-occurrence pairs across libraries

Twelve libraries were compared (10 mouse, 2 human). The two smallest libraries, one from each species, were left out as underpowered for this analysis (M_s2r1, 346 droplets; H_s2r1, 331 droplets). The analysis was restricted to one-to-one mouse–human orthologs with at least two significant co-occurrence partners in both species (2,784 genes; 3,873,936 gene pairs); the same universe was used for mouse–mouse comparisons. Co-occurrence was re-tested in each library from its count matrix as described above, and a pair was called when FDR < 0.01 with at least two co-detecting droplets.

For two libraries A and B, the pairs tested in both were cross-tabulated by whether they were called in A and in B. Since the probability that a pair is called rises with transcript abundance, these tables were formed within 20 equal-sized abundance strata and combined as the Mantel–Haenszel common odds ratio: the odds that a pair called in A is also called in B, relative to pairs of the same abundance tested in both libraries but not called in A.

### Synaptic RNA Co-occurrence Explorer (Shiny app)

To enable interactive exploration of RNA co-occurrence networks, we developed a Shiny-based application that renders human and mouse synaptic co-occurrence datasets as queryable, force-directed graphs (https://synseq-mccarrolllab.shinyapps.io/proxSyn/). The tool accepts user-specified gene sets and returns the top co-occurrence partners for each gene after fold-change filtering, with optional restriction to neuron–neuron edges. Networks can be displayed for human, mouse, or shared human–mouse pairs. Users may highlight genes of interest, visualize primary and secondary interaction neighborhoods, and optionally compute de novo network communities using Leiden clustering^112^ (implemented in *igraph*). The application supports downloading of edge tables and module assignments. This tool serves as an interactive companion to the analyses presented in the manuscript and allows users to interrogate the structure, specificity, and modularity of synaptic RNA co-occurrences.

Networks were rendered using force-directed graphs (*visNetwork* implementation of the *ForceAtlas2* layout). Node positions are optimized under repulsive and spring forces, with edges weighted by their observed-over-expected fold-change (o/e FC), such that stronger co-occurrences exert proportionally greater attractive force during layout stabilization.

### Hierarchical clustering based on RNA–RNA co-occurrence

#### Clustering frame

To identify groups of transcripts with similar RNA co-occurrence profiles, we started from all 162,451 mouse pairs called in at least two libraries (FDR < 0.01, o/e FC > 1.6). We first applied an expression filter: a transcript passed in a library if its UMIs, summed over that library’s droplets, exceeded the larger of 5 and 0.05% of the library’s droplet count, and a pair was kept only if both transcripts passed in at least two libraries (162,422 pairs). Among these, strong pairs were those with a mean o/e FC ≥ 5 across the calling libraries (10,401 pairs among 3,545 transcripts). Transcripts with at least three strong partners were retained (1,962), and the strong pairs between retained transcripts formed the clustering frame: 8,311 pairs among 1,962 transcripts. This frame also served as the background for every module-level test in this study.

For each transcript, we built a profile of its o/e FC with each of the other transcripts in the frame, setting pairs outside the 8,311-pair frame to 1. We then calculated Spearman correlations between profiles, so that transcripts sharing the same partners were correlated. We clustered the 1,962 × 1,962 correlation matrix hierarchically (pheatmap in R; Ward.D2 linkage, correlation distance) and cut the tree into 140 clusters. To test the robustness of these assignments, we also partitioned the same matrix independently by k-means (k = 140).

#### Module selection

Candidate clusters were the hierarchical (Ward.D2) clusters with more than 10 transcripts and at least three within-cluster co-occurrence pairs in the full co-occurrence network (**Table S3**), plus – within the largest hierarchical cluster (225 transcripts with weakly correlated profiles) – the k-means clusters with at least 10 members whose mean pairwise correlation exceeded that of random sets of the same size (permutation p < 0.05). Module membership was then determined by requiring the two partitions to agree, with the exceptions described below. The transcripts of a hierarchical cluster are distributed over several k-means clusters. A k-means cluster that contained at least three transcripts of the hierarchical cluster was taken as supporting that cluster, and the transcripts of the hierarchical cluster that it contained were retained; a transcript whose k-means cluster contained fewer than three transcripts of the hierarchical cluster, i.e. one that k-means had grouped with other transcripts, was excluded.

Two modules, M02 (17 transcripts) and M03 (30 transcripts), were adopted from k-means clusters. One transcript, *Arpc3*, was retained in M06 based on its known functional association with the Arp2/3 complex subunit Arpc4, despite being assigned to the cluster only by hierarchical clustering. A candidate was reported as a module if it (i) contained at least 10 transcripts after this step, (ii) carried more within-cluster co-occurrence pairs than expected at the dataset-wide pair density, (iii) included at least one within-cluster pair in the STRING physical subnetwork (v12.5, combined score ≥ 400), (iv) was enriched for at least one functional annotation (FDR < 0.05, see below), and (v) contained fewer than five nuclear-fraction marker transcripts (**Table S1**). Twelve clusters met these criteria, comprising 284 transcripts, 236 of which were assigned to the same group by both partitions, and were designated M01–M12 (**Table S4**). One further candidate that met these criteria encompassed canonical glial markers (among them *Aldoc, Dbi, Cryab, Apoe, Ptgds and Ptn*) and was excluded; its transcripts are listed in **Table S4** (initial_clusters, hierarchical cluster 58).

For visualization in **Figure 3A**, retained modules were ordered by hierarchical clustering (Ward.D2) of the correlations between their average co-occurrence profiles, placing modules with similar partner profiles next to one another.

#### Functional enrichment analysis

We tested each module for enrichment of functional annotations from Gene Ontology^113^ (biological process, cellular component, and molecular function; MGI^108^ annotations dated May 21, 2026; go-basic dated July 26, 2026), KEGG^114–116^ (mouse, October 2, 2026), Reactome^117^ (mouse, release 97), PANTHER^118^ (pathways, release 3.6.8), WikiPathways^119^ (mouse, September 10, 2026), and SynGO^2^ (cellular component and biological process, release 20231201). For SynGO, mouse genes were mapped to their one-to-one human orthologs. For the pooled test of all module genes, the 274 mapped module genes were compared with the background over the 27 SynGO cellular-component terms with at least three module genes, with Benjamini–Hochberg adjustment over these terms.

Enrichment was assessed using one-sided Fisher’s exact tests, considering terms containing at least three genes from a given module. The background consisted of the 1,962 transcripts used for clustering, restricted to genes annotated in the corresponding database (for SynGO, 1,871 genes with one-to-one human orthologs). P values were adjusted using the Benjamini–Hochberg procedure separately for each module and database or ontology, and terms with FDR < 0.05 were considered significantly enriched.

#### Protein–protein interactions

Protein–protein interactions were taken from STRING v12.5 (Mus musculus)^70^. For each module we counted the within-module gene pairs linked in the physical subnetwork (combined score ≥ 400) and in the full functional network (combined score ≥ 400). Within-module pairs that are both co-occurrence pairs (**Table S3**: FDR < 0.01, o/e FC > 1.6, ≥ 2 libraries) and STRING-linked are reported separately (**Table S4**).

#### Cell-class expression of module transcripts

Expression of module transcripts across cortical cell classes was taken from the Allen Brain Cell Atlas whole-brain 10x dataset^68^, using all isocortex cells (10x v2 and v3) across the named subclasses. Cells were grouped into 15 classes: seven glutamatergic (L2/3 IT, L4/5 IT, L5 IT, L5 PT, L5/6 NP, L6 IT, and L6 CT), four GABAergic (Lamp5, Vip/Sncg, Sst, and Pvalb), and four non-neuronal (astrocytes, oligodendrocytes, microglia, and vascular/leptomeningeal cells). Specifically, L5 PT included L5 ET CTX; L6 CT included L6 CT CTX and L6b CTX; Lamp5 included Lamp5 and Lamp5-Lhx6; Pvalb included Pvalb and Pvalb-chandelier; astrocytes corresponded to Astro-TE; oligodendrocytes included OPC and Oligo; microglia included Microglia and BAM; and the vascular/leptomeningeal class included VLMC, pericytes, smooth muscle cells, and endothelial cells.

For each cell class, we summed raw transcript counts across all cells and normalized by the total number of counts in that class to obtain counts per million (CPM). Expression values were log-transformed [log(1 + CPM)] and standardized separately for each transcript across the 15 classes (z-scores), allowing comparisons of relative expression patterns across cell classes. One module transcript (A830039N20Rik) was absent from the atlas and excluded, leaving 283 transcripts.

For each module and cell class, we tested whether the distribution of transcript expression z-scores differed from zero using a two-sided one-sample Wilcoxon signed-rank test. P values were adjusted by the Benjamini–Hochberg procedure across all 180 module–cell-class combinations (**Table S4**).

### RIBOmap spatial colocalization analysis

#### Dataset and coordinates

We analyzed the publicly available RIBOmap dataset of Zeng et al.^69^, comprising per-amplicon tables for two coronal hemisections of one adult mouse brain. Each amplicon carries a gene identity and a three-dimensional position (x, y, and optical-plane index) in pixel/plane units. Positions were converted to physical distances using the reported imaging voxel size: 90 × 90 × 300 nm for section 1 and 140 × 140 × 350 nm for section 2 (63× and 40× objectives, respectively). Amplicons assigned to a cell body by the deposited ClusterMap segmentation were classified as somatic; the remaining unassigned amplicons, which lie in the neuropil (dendritic and axonal processes), were used for all analyses.

#### Regions of interest

For each section, a tracing image was generated showing somatic amplicons for *Slc17a7*, which mark the excitatory-neuron layers of the neocortex and hippocampus, somatic amplicons for *Mbp*, which mark the white matter bounding them, and four fiducial marks at known coordinates (asterisks placed near the corners of the image, outside the tissue). The outlines of the neocortex (full thickness, from the pial surface to the white matter) and of the hippocampus were traced by hand on this image as closed curves, leaving the fiducial marks in place; the outlines of section 1 are shown in **Figures 2D** and **3C**. To convert the drawings to tissue coordinates, the positions of the four fiducial marks in the annotated image were regressed on their coordinates (one linear fit per axis). Each traced curve was rasterized on a grid of 5 × 5 image pixels, small gaps in the line were closed and the enclosed area was filled. An amplicon was assigned to a region when its converted position fell inside the mask. The masks covered 7.10 and 7.98 mm^2^ of neocortex and 2.24 and 2.34 mm^2^ of hippocampus in sections 1 and 2. Neocortex and hippocampus were analyzed separately, and molecules and colocalization events were identified within each section, and their counts were summed across the two sections within each region.

#### Molecule de-duplication

Since a single rolling-circle amplicon can be detected on more than one optical plane (planes are 300 nm apart in section 1 and 350 nm in section 2) and may therefore be called more than once, raw reads might over-count molecules. For each gene, reads separated by <1 µm in three-dimensional Euclidean distance were grouped into single molecules by single-linkage connected components and represented by their centroid; any group with a diameter exceeding 1 µm was subdivided by complete-linkage clustering so that no molecule spanned more than 1 µm. This collapsed ∼6–20% of reads (1.07–1.25 reads per molecule).

#### Test set selection for pairwise colocalization analysis

Neuronal transcripts were defined from single-nucleus RNA-seq of mouse neocortex. Droplets of the two mouse nuclear libraries with at least 400 detected genes and more than 60% intronic reads were kept as nuclei (8,850 and 4,075) and pooled (12,925 nuclei), counting exonic and intronic reads. Each nucleus was classified as neuronal or non-neuronal based on marker gene expression. The neuronal markers were *Snap25, Syt1 and Rbfox3* (pan-neuronal) and *Gad1, Gad2 and Slc32a1* (inhibitory); the non-neuronal markers were *Aqp4, Gja1 and Slc1a3* (astrocytes), *Plp1* and *Mog* (oligodendrocytes), *Pdgfra* and *Cspg4* (oligodendrocyte precursors), *Cx3cr1, C1qb, Csf1r, Tmem119, C1qa and Ctss* (microglia), *Cldn5, Flt1 and Pecam1* (endothelial cells) and *Pdgfrb, Vtn* and *Rgs5* (pericytes). Nuclei with a neuronal share of at least 90% were taken as neurons (11,395) and nuclei with a share of at most 10% as non-neuronal (346). The remaining 1,184 nuclei were excluded.

For each of the 18,288 genes with more than 20 UMIs across all nuclei, we computed the mean UMI count per nucleus in neurons and in non-neuronal nuclei from raw counts, over the nuclei of both libraries pooled. A gene was taken as neuronal when the neuronal mean was at least twice the non-neuronal mean (10,248 genes). Of these, we kept the 2,098 that were also enriched in synaptosomes relative to nuclei in the fraction comparison (FDR < 0.05, log_2_ fold change > 0.25; **Table S1**). For the analysis we retained the 140 of these genes, excluding those encoding cytosolic ribosomal proteins (also excluded from the co-occurrence datasets), with more than 300 neuropil molecules in both regions (**Table S3**). Among these genes, 1,818 pairs were significant in droplets; 3,927 were tested but never significant, and 1,637 were never co-encapsulated and were therefore never tested. Droplet-significant pairs were compared with these two null sets. A further 2,348 pairs were significant in only one library and were excluded from the comparison.

#### Pairwise colocalization analysis

For each pair we computed a colocalization rate, N / (nA × nB), expressed per million molecule pairs, where N is the number of molecule pairs of the two genes lying within 1 µm of each other in 3D and nA and nB are the two genes’ molecule counts. The rates of the 1,818 synaptosome pairs were compared with the two sets of null pairs (pairs not significant and pairs not tested, as described above) drawn from the same 140 genes. To match the null pairs to the synaptosome pairs in abundance, all pairs were binned by the decile of the lower and of the higher molecule count of the two genes, and each null pair was weighted by the ratio of synaptosome to null pairs in its bin. The 1,818 pairs share genes, so confidence intervals were derived from a bootstrap over genes rather than pairs (10,000 draws; each pair weighted by the product of the number of times its two genes were drawn), and the difference in mean rate was tested with a one-sided z-test. Neocortex and hippocampus were analyzed separately on the same pairs.

#### Module colocalization analysis

Each co-occurrence module was tested separately in neocortex and hippocampus. For every module gene we measured the fraction of its molecules that lie within 1 µm (3D) of a molecule of another gene in the same module, and averaged these fractions over the module’s genes. To obtain a null, each module gene was replaced by a non-module gene of similar abundance and the same statistic was recomputed; this was repeated 1,000 times. We report the enrichment S, the observed value divided by the mean of the null values, with an empirical p value, (1 + number of null values ≥ observed) / 1,001, corrected across modules within each region by Benjamini–Hochberg. Only genes with at least five colocalization events within 1 µm, counted on de-duplicated molecules, entered the statistic, and a module was tested in a region only if at least three of its genes passed this floor; modules with fewer eligible genes are reported as not testable.

### Rare-variant burden analysis

#### Cohorts

To determine whether synaptic RNA co-occurrence modules concentrate genetic risk for brain disorders, we examined rare damaging variants in five exome-sequencing cohorts: schizophrenia (SCHEMA releases 1^71^ and 2^72^; merged at the variant level [see below]; 92,288 cases, 212,390 controls), epilepsy (Epi25^73^; 20,979 cases, 33,444 controls), bipolar disorder (BipEx 2.0^74^; 64,435 cases, 168,101 controls), autism spectrum disorder^75^ (63,107 de novo variants in 38,680 probands) and developmental disorders and intellectual disability (DD/ID^76^; 31,058 parent–offspring trios).

SCHEMA 2 retains 19,919 of the 24,248 cases and 35,519 of the 97,322 controls of SCHEMA 1^72^. To combine releases, the variant-level tables of the two were merged. SCHEMA 1 variants were mapped from GRCh37 to GRCh38 (using UCSC hg19ToHg38 chain) and matched to SCHEMA 2 variants by position and alleles. A variant reported by both releases with identical case and control carrier counts was counted once; where the counts differed, the larger count was taken, separately for cases and for controls; a variant reported by one release only kept its counts. Variants with a merged minor allele count above 5 across cases and controls were excluded (as per SCHEMA 1, thus restricting to ultra-rare variants), and per-gene carrier counts were the sums of the retained allele counts. Cohort totals were the SCHEMA 2 totals (87,959 cases, 150,587 controls) plus the SCHEMA 1 samples not carried into SCHEMA 2 (24,248 − 19,919 cases and 97,322 − 35,519 controls, as reported before SCHEMA 2 sample QC), 92,288 cases and 212,390 controls in all.

#### Gene sets

Mouse genes were mapped to their one-to-one human orthologs as described above (*Mouse–human orthologs*). Analyses were restricted to constrained genes, defined as having at least one transcript with pLI > 0.9 in gnomAD v4.0^77^. For X-linked genes, which lack pLI scores in gnomAD v4.0, we used gnomAD v2.1.1^107^. Of the 1,962 genes in the clustering frame, 1,871 had a one-to-one human ortholog. Each cohort was tested on the constrained genes present in its results table. A module was tested only where at least five of its genes are constrained, leaving 10 testable modules in schizophrenia, epilepsy and bipolar disorder, and 9 in ASD and DD/ID. M05 and M08 were untestable in every cohort.

#### Variant classes

The primary burden analyses (**Figure 4**; bipolar disorder and autism in **Figure S5**) used protein-truncating variants (PTVs) in schizophrenia and bipolar disorder; PTVs and damaging missense variants (MPC ≥ 2) in epilepsy (as classified by Epi25); de novo PTVs and missense variants (MPC ≥ 2) in autism; and de novo PTVs and all missense variants in DD/ID, for which MPC annotations were unavailable. We additionally examined the contributions of individual variant classes in separate analyses (**Figure S5**), including damaging missense variants in schizophrenia and in bipolar disorder (as classified by BipEx 2.0), and synonymous variants as a negative control in autism. For schizophrenia, protein-truncating variants were the high-confidence loss-of-function calls of each release (frameshift, stop-gain and splice-donor or -acceptor variants as annotated in each release’s variant table, excluding calls flagged low-confidence by LOFTEE in SCHEMA 2), and damaging missense variants were those with MPC ≥ 2 in the variant tables of both releases.

#### Tests

In the case–control cohorts, carriers were counted (for each variant class) across the constrained genes of a gene set and compared between cases and controls by Fisher’s exact test, giving an odds ratio. In the trio cohorts, observed de novo variants in the gene set were compared with the summed per-gene mutational expectation by Poisson test, giving a rate ratio against all other genes. Per-gene mutation rates for the two trio cohorts were obtained from the supplementary data of the autism study.

The constrained background (i.e. the 797 constrained genes of the clustering frame) was first tested as a single gene set in each cohort separately (restricted to the genes present in that cohort’s per-gene table: 797 in SCHEMA, 781 in Epi25, 786 in BipEx, 767 in the autism cohort and 765 in DD/ID; these are the numbers shown in **Figure 4A**), and is reported with its P value. Each module was then tested for enrichment against two references: The first test asked whether the module was enriched relative to the cohort baseline: cases versus controls in the case–control cohorts, or observed versus expected de novo counts in the trio cohorts. The second asked whether the module was enriched beyond the rest of the constrained background. With a and b the summed case and control carrier counts in the module’s constrained genes, c and d the same counts in the other constrained genes of the background, N_case and N_control the cohort sizes, o and e the observed and expected de novo counts in the module’s genes, and o_ref and e_ref the same sums over the reference genes, the four tests are:

● **Cohort Fisher:** [a, b; N_case − a, N_control − b], OR = (a/(N_case − a)) / (b/(N_control − b)).
● **Background Fisher**: [a, b; c, d], OR = (a/b) / (c/d).
● **Cohort Poisson**: o/e vs o_ref/e_ref over all other genes.
● **Background Poisson**: o/e vs o_ref/e_ref over the other constrained genes.

All Fisher and Poisson tests are two-sided. Modules with fewer than five constrained genes were not tested (ten of twelve were tested in schizophrenia, epilepsy and bipolar disorder, and nine in autism and DD/ID). P values were adjusted by the Benjamini–Hochberg procedure within each cohort across its testable modules, separately for the cohort and the background comparisons, and a module was called enriched when both adjusted P values were below 0.05. Counts are per gene, so an individual with qualifying variants in two module genes contributes twice; the tests treat gene-level counts as independent.

#### Robustness

Each gene’s contribution was quantified by leave-one-out. A gene’s share of the module’s excess is its case carriers minus the number expected from the control rate (or its observed minus expected de novo count), divided by the module’s total excess. The reported state is set by leave-two-out: an association is called module-level where it survives removal of the module’s two largest contributors (p < 0.05, same direction), meaning at least three genes carry it. The re-test uses cohort controls as the reference for the case–control cohorts and the rest of the background for the trio cohorts.

### RNA-binding protein motif analysis

#### Motif sets

RBP k-mer preferences were taken from two in vitro assays. For RNA Bind-n-Seq (ENCODE^81^), we used the 6-mer enrichments (R) at the non-zero protein concentration with the highest maximum R. For RNAcompete (CISBP-RNA 2.00^120^), we used the 7-mer Z-scores from the human experiment of the Ray et al. compendium^83^ (65 RBPs); for the 11 RBPs without one, the human experiment of Sasse et al.^82^ as deposited in CISBP-RNA 2.00.

Each RBP was represented by the 15 k-mers with the highest value in its experiment. RBPs were restricted to those with a one-to-one mouse ortholog expressed in neurons (mean ≥ 1 CPM across the cortical neuronal clusters of the Allen Brain Cell Atlas), giving 79 proteins with Bind-n-Seq data and 76 with RNAcompete data (**Table S5**). Motifs measured on human proteins were applied to mouse 3′ UTRs through these orthologs, assuming conserved binding specificity (the three KH domains of PCBP2 are identical in human and mouse). RBPs with sites in fewer than 20 transcripts were excluded.

#### 3′ UTR sequences

For each gene we used the 3′ UTR of its Ensembl 109 canonical transcript. For 29 genes the canonical transcript has no annotated 3′ UTR. In such cases the longest annotated 3′ UTR of the gene was taken. The test universe comprised the 1,941 genes, of the 1,962-gene clustering background, with an annotated 3′ UTR.

#### Motif screen

For each RBP, sites were counted as non-overlapping occurrences of its bound k-mers, scanned 5′ to 3′; an occurrence overlapping the previously accepted site by at least one nucleotide was not counted. For each RBP and each of the 11 neuronal modules (the microglial module was not tested, although its genes remained in the background set), we fitted a quasi-Poisson regression of site count on log 3′ UTR length and module membership across all transcripts. The exponentiated module coefficient estimates the fold change in expected site count for module transcripts relative to the background set at a given 3′ UTR length, and was tested one-sided using a Wald t-test. P values were corrected by the Benjamini–Hochberg procedure separately within each assay (869 tests for RNA Bind-n-Seq and 836 for RNAcompete), and an RBP–module pair was considered significant if it passed FDR < 0.05 in both assays.

For PCBP2 × M01, the number of module transcripts with more sites than predicted by the background fit (the same regression without the module term) was compared with the other transcripts by logistic regression with log length as covariate (one-sided Wald z); the expected count is the sum of the fitted probabilities from the model without the module term over the 36 M01 transcripts. Per-RBP experiments, k-mers and all test results are in **Table S5**.

#### RIP-qPCR analysis

For each transcript, capture was quantified as the fold enrichment of the immunoprecipitate over the unbound fraction, 2^Cq(unbound)−Cq(RIP)^, where Cq is the quantification cycle of each fraction. Equal RNA masses of the two fractions were reverse-transcribed, so this metric ranks transcripts within one immunoprecipitation and is not a percent of input. Twelve transcripts were compared: six M01 transcripts (*Shank1, Jph4, Ank3, Syne1, Slc12a5, Spock1*) and six transcripts outside M01 (*Grm5, Gria3, Syt1, Camk4, Gap43, Rps18*). PCBP2 sites were counted over the whole canonical transcript (Ensembl 109; for Ank3, whose canonical transcript has no 3′ UTR, the longest annotated transcript was chosen), as non-overlapping occurrences of the 15 PCBP2 Bind-n-Seq 6-mers used in the screen. Fold enrichment was compared between the two groups by exact two-sided Wilcoxon test, summarized per group as the median, and related to site count across the 12 transcripts by Spearman correlation, also after leaving each transcript out in turn and after controlling for transcript length (partial Spearman correlation).

### PCBP2–PSD-95 proximity analysis

#### Dendrite mask

In each imaging field, the MAP2 channel was smoothed (Gaussian, σ = 2 px) and thresholded at 0.25 × the Otsu value of the raw image’s non-zero pixels, closed with a disk of radius 3 px, and isolated fragments < 1 µm^2^ removed. Cell bodies, including the perinuclear cytoplasm, were then selected from the mask by hand on the MAP2/DAPI composite, and removed from the mask. Isolated fragments < 1 µm^2^ were then removed again. The threshold was chosen before any statistic was computed, as the one that best traced MAP2 immunofluorescence along dendrites, and applied to all fields.

#### Puncta

PCBP2 and PSD-95 puncta were detected within the dendrite mask as local maxima of the top-hat-filtered channel (disk radius 6 px; maxima ≥ 3 px apart) above the 99.5th (PCBP2) or 99.3rd (PSD-95) percentile of the filtered values inside the mask: 795 PCBP2 and 1,275 PSD-95 puncta in five imaging fields (four single fields and one stitched scan of six tiles).

#### Statistics

For every PCBP2 punctum the distance to the nearest PSD-95 punctum was measured, and conversely for every PSD-95 punctum; the median distance and the fractions of PCBP2 puncta within 0.5 and 0.3 µm of a PSD-95 punctum were compared to random placement: in each field, the same numbers of PCBP2 and PSD-95 puncta were placed uniformly at random on distinct pixels of the dendrite mask, and the statistics were recomputed (1,999 placements). One-sided P values were computed as (1 + the number of placements at least as extreme as the observed value) / (1 + the number of placements).

### Use of AI-assisted tools in data analysis

Analyses were designed, performed and interpreted by the authors. Anthropic’s Claude (Fable 5.1 and 5.2) was used as a coding assistant to help implement permutation and bootstrap null models, derive molecule positions from published RIBOmap per-read data, and debug and optimize scripts in R and Python. All code and outputs were reviewed, tested and verified by the authors, who take full responsibility for the results.

## Supplementary Tables

**Table S1.** Transcript markers of mouse cortical synaptosome, cytosol and nuclear fractions.

**Table S2**. Mouse and human transcript abundance in synaptosomes, with cell class assigned from *Allen Brain Cell Atlas* expression ratios.

**Table S3**. List of RNA–RNA co-occurrence pairs in mouse and human synaptosomes: cell-class labels, network membership and in situ RIBOmap colocalization.

**Table S4**. Co-occurrence modules: membership, initial clusters, intramodule pairs, functional enrichment, rare-variant burden, in situ colocalization and cell-type expression.

**Table S5.** RNA-binding protein motif screen of module 3′ UTRs with Bind-n-Seq and RNAcompete motifs.

**Table S6**. qPCR primers and human brain sample metadata.

---

**Figure S1.**
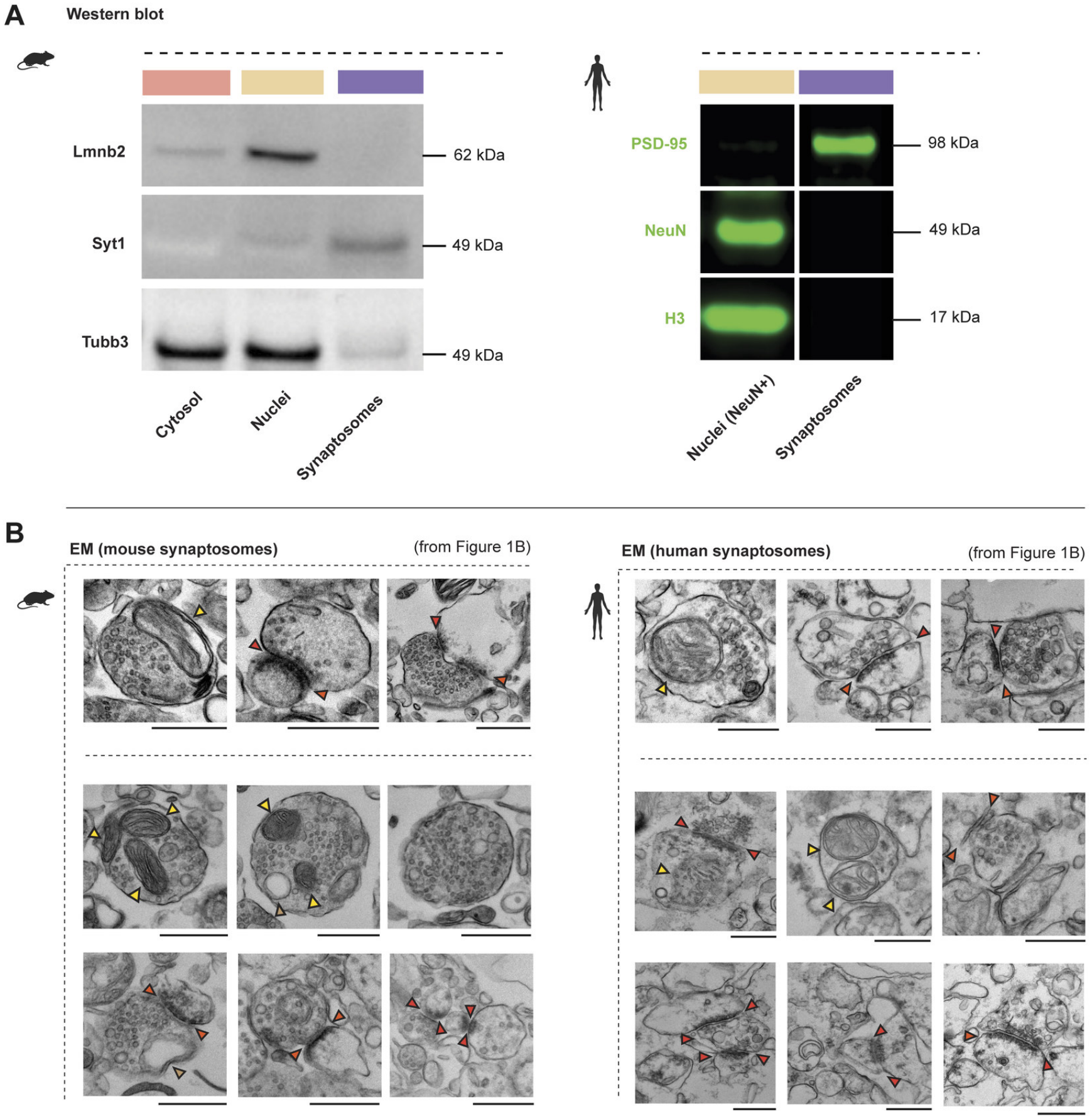
Biochemical and morphological validation of synaptosome isolation. (**A**) Western blot analysis of protein markers in subcellular fractions co-isolated from fresh mouse dorsolateral neocortex (left) and frozen human primary visual cortex (BA17; right). Mouse: Lmnb2 (nuclear lamina), Syt1 (synaptic vesicles) and Tubb3 (neuronal cytoskeleton) in cytosol, nuclei and synaptosomes. Human: PSD-95 (postsynaptic density), NeuN (nucleus and perinuclear cytosol) and histone H3 (nucleus) in nuclei and synaptosomes. The human nuclear fraction consists of NeuN-positive neuronal nuclei purified by fluorescence-activated nuclei sorting (**Methods**). Molecular-weight markers (kDa) are shown on the right. (**B**) Electron microscopy (EM) of synaptosomes isolated from fresh mouse hippocampus (left) and frozen human BA32 (right). Top: original grayscale images corresponding to pseudo-colored panels in Figure 1B. Bottom: additional representative fields. Red arrowheads highlight presynaptic terminals apposed to postsynaptic densities; yellow arrowheads indicate mitochondria. Scale bar: 500 nm.

**Figure S2.**
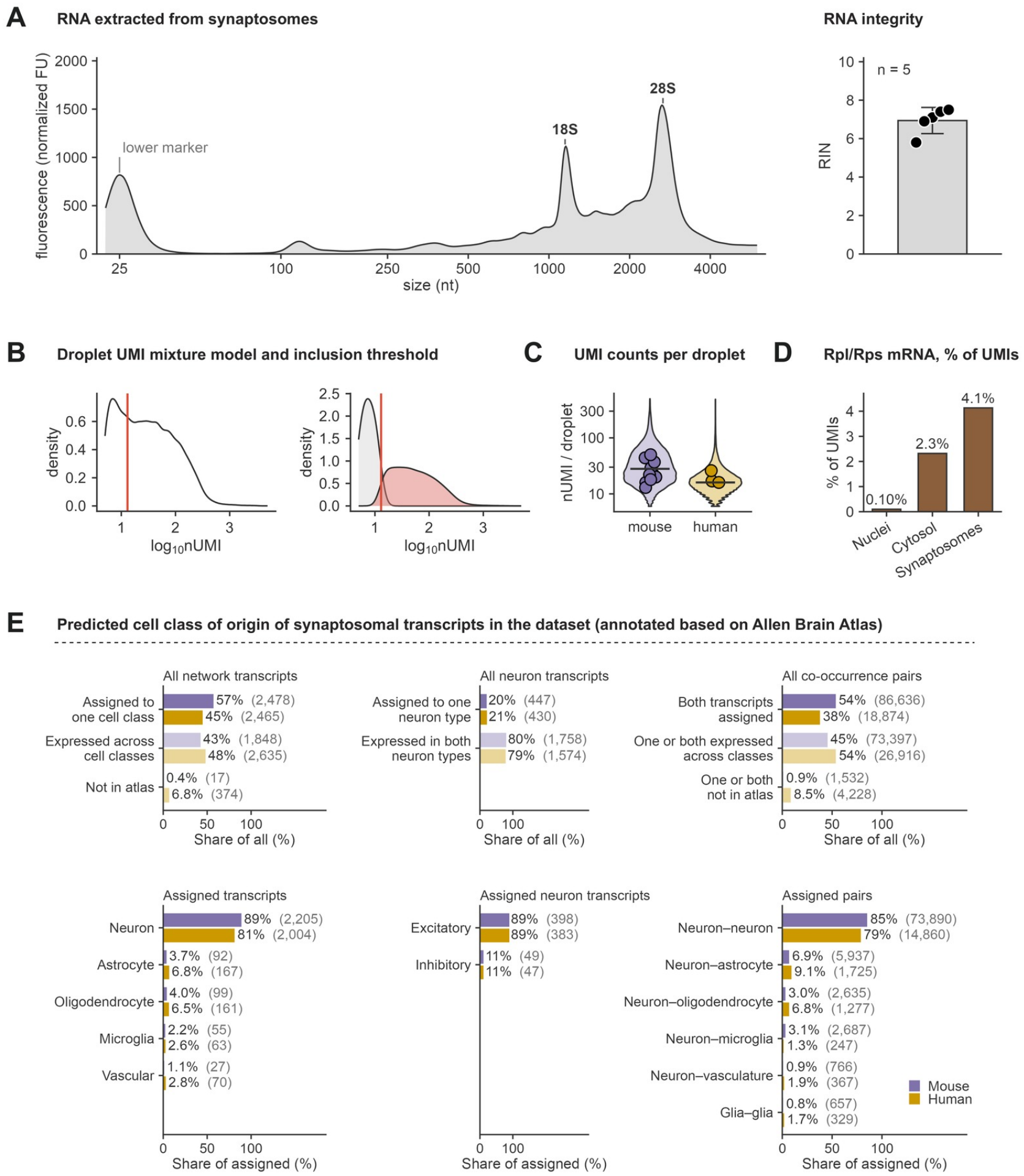
Benchmarking of droplet-based synaptosome RNA-seq libraries. (**A**) Integrity of bulk RNA extracted from synaptosomes, assessed by TapeStation. Left: electropherogram of one synaptosome RNA preparation from mouse neocortex. Right: RNA integrity number equivalent (RINe) for synaptosomal RNA across 5 replicates (mean ± SD, 6.9 ± 0.7). (**B**) Density plots of log-transformed UMI counts from individual droplets modeled with a two-component Gaussian mixture. Left: combined distribution. Right: fitted mixture components representing ambient background (gray) and synaptosomes (red). Vertical line marks the threshold used to distinguish synaptosome-containing droplets. (**C**) Violin plots show the distribution of UMI counts per droplet across all analyzed droplets (mouse, 372,419, n = 11; human, 134,719, n = 3), on a log_10_ scale. Droplets were retained if they exceeded the library’s ambient threshold (B); carried more than 5 and fewer than 500 UMI; had fewer than 10% intronic reads and no more than 75% mitochondrial, 20% ribosomal and 20% intergenic reads, and at least 3 detected genes. Points, median UMI per library, jittered horizontally. Horizontal lines mark the median across all droplets of that species (mouse, 28; human, 16). (**D**) Ribosomal-protein mRNAs across neocortical fractions. Bars, share of UMIs from cytosolic ribosomal-protein genes (Rpl/Rps, 98 genes) in the nuclear, cytosolic and synaptosomal droplets of Figure 1E**–F**. (**E**) Cell class of origin of the transcripts composing the mouse and human co-occurrence datasets (mouse, 4,343; human, 5,474; **Table S2**). A transcript was assigned to a cell class if it was expressed at least twice as highly there (UMIs per cell) as in any other class in the Allen Brain Cell Atlas of the mouse isocortex^68^; otherwise it was scored as expressed across cell classes. Human transcripts take the class of their one-to-one mouse ortholog; those without an ortholog in the atlas are listed as not in atlas. Top row: assignment call, as a share of all transcripts (left), of all neuron-assigned transcripts (middle; mouse, 2,205; human, 2,004) and of all co-occurrence pairs (right; mouse, 161,565; human, 50,018; **Table S3**). A pair is assigned only if both of its transcripts are. Bottom row: composition of the assigned fraction. Left, assigned transcripts (mouse, 2,478; human, 2,465) by cell class. Middle, neuron transcripts assigned to one neuron type (mouse, 447; human, 430), excitatory or inhibitory, by the same rule. Right, assigned pairs (mouse, 86,636; human, 18,874) by the classes of their two transcripts: both neuronal; one neuronal and one astrocytic, oligodendrocytic, microglial or vascular; or both glial (astrocyte, oligodendrocyte or microglia). Pairs of a glial and a vascular transcript, or of two vascular transcripts (mouse, 64; human, 69), are counted among assigned pairs but not shown.

**Figure S3.**
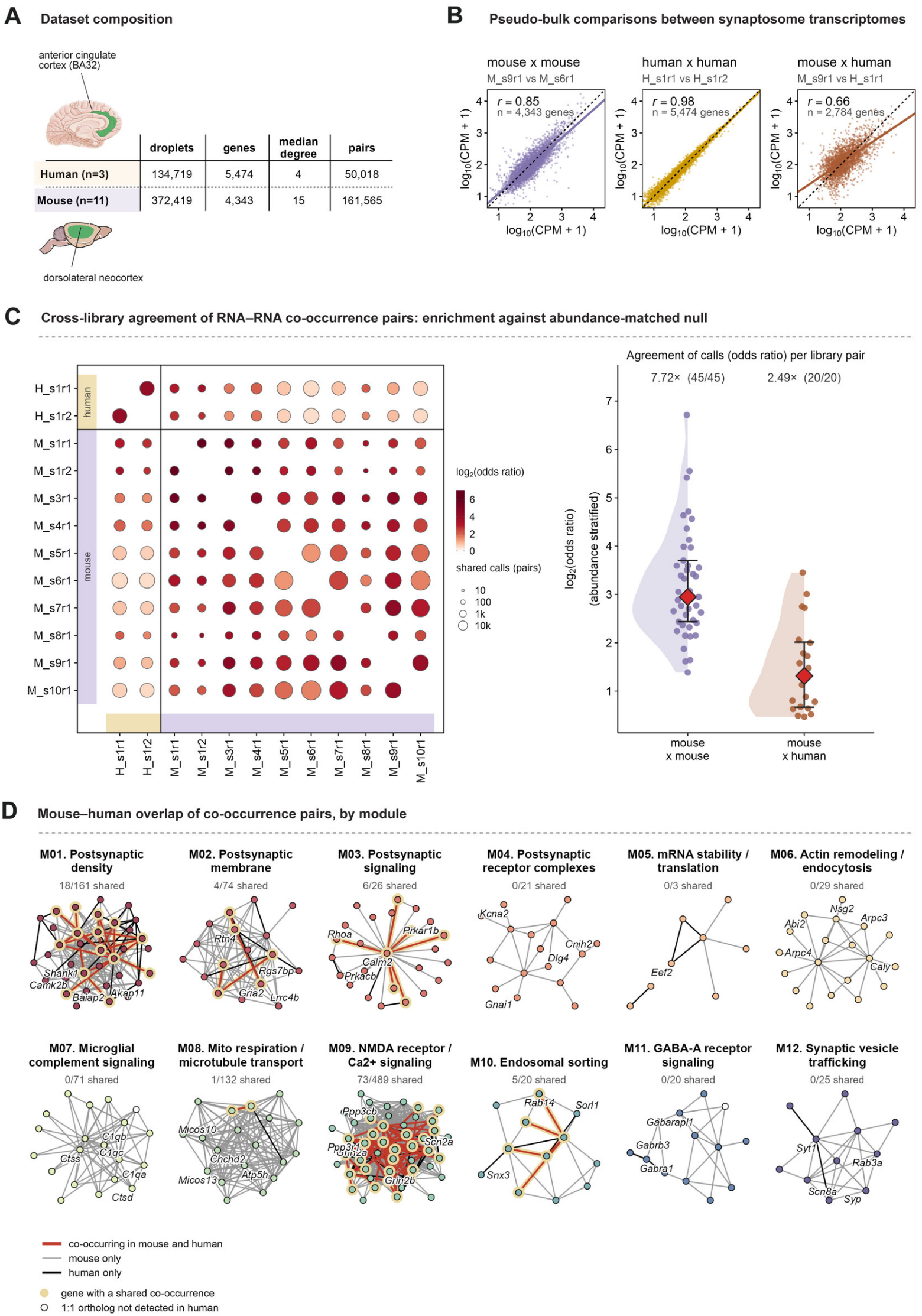
Dataset composition and reproducibility of RNA–RNA co-occurrence across libraries and species. (**A**) Dataset composition and sampled cortical regions: mouse dorsolateral neocortex (n = 11 libraries; 372,419 droplets) and human BA32 (n = 3 libraries; 134,719 droplets). Pairs are significant co-occurrences (FDR < 0.01, o/e FC > 1.6, called in at least 2 of 11 mouse libraries or 1 of 3 human libraries) between transcripts that each have at least two significant partners (161,565 mouse; 50,018 human; **Table S3**); genes are the transcripts in these pairs (4,343 mouse; 5,474 human); median degree is the median number of partners per gene (15 mouse; 4 human). (**B**) Correlation of synaptic transcript abundance (log_10_(CPM + 1), pseudo-bulk across droplets). Library identifiers indicate the sample (s, one brain) and the replicate library from that brain (r). For each comparison, only genes with at least two significant co-occurrence partners are analyzed and plotted: 4,343 in the mouse panel (Pearson r = 0.85), 5,474 in the human panel (r = 0.98, two replicate libraries from one donor); the cross-species panel takes the 2,784 one-to-one orthologs among such genes in both species (r = 0.66). Comparisons were run among 10 mouse and two human libraries, after excluding the smallest library of each species (M_s2r1, 346 droplets; H_s2r1, 331 droplets). Panels show one example comparison per condition; subtitles name the two libraries compared (M, mouse; H, human); dashed line, y = x; solid line, linear fit. Median r is 0.73 within mice (45 comparisons) and 0.60 between species (20). The two mouse replicates of one brain (M_s1r1 vs M_s1r2) correlate at r = 0.95, against 0.90 for the closest pair of different brains. (**C**) Agreement of RNA–RNA co-occurrence pair calls between libraries. Pairwise comparison among 12 libraries (10 mouse, 2 human, marked by purple and gold sidebars); the same two small libraries were excluded as in (B). Pairs are drawn from the 2,784 one-to-one ortholog genes with at least two significant co-occurrence partners in both species. Left, agreement of calls (FDR < 0.01) between two libraries expressed as the Mantel–Haenszel odds ratio: the odds that a pair called in one library is called in the other, relative to pairs of the same transcript abundance tested in both libraries but not called in the first (2 × 2 cross-tabulation within 20 abundance strata; **Methods**). Color, log_2_(odds ratio); size, number of shared pairs. Right, the same statistic per library pair on a log_2_ axis. Each point is one comparison, the diamond is the median and the bar is the interquartile range. The odds ratio exceeds 1 in all 45 mouse × mouse comparisons (median 7.7; IQR 5.4–13.0) and in all 20 mouse × human comparisons (median 2.5; IQR 1.6–4.0). (**D**) Mouse–human overlap of co-occurrence pairs within the RNA modules (Figure 3). Nodes are module genes with a strict one-to-one ortholog, filled in the module’s assigned color, or white where the ortholog is not detected in the human data; a yellow ring marks genes with at least one pair shared across species. Edges are pairs called in mouse only (gray), in human only (black), or in both species (red, on a yellow halo). Mouse pairs are called in at least 2 of 11 libraries, human pairs in at least 1 of 3. Above each network: pairs shared with human, out of the mouse pairs among the genes drawn.

**Figure S4.**
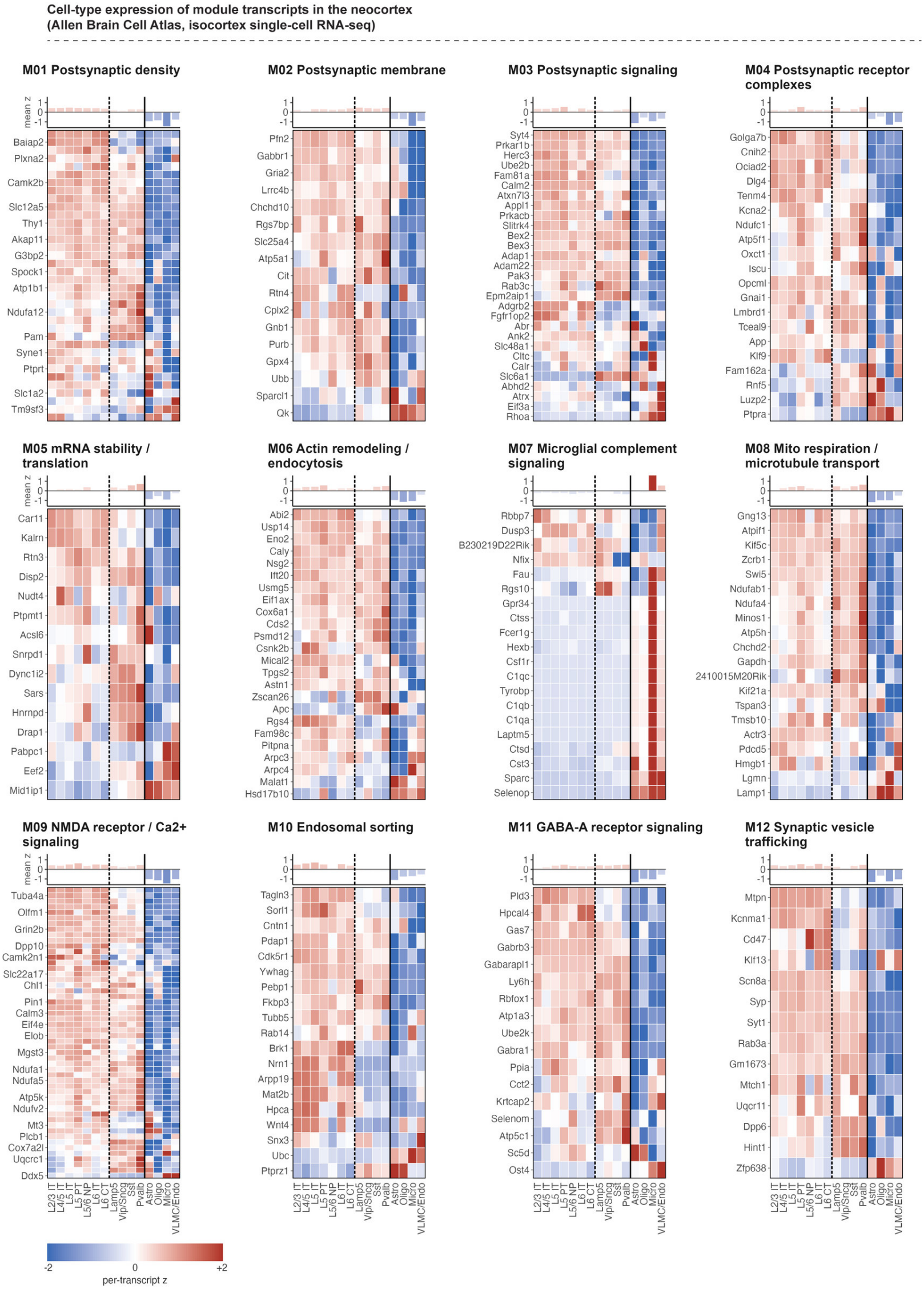
Cell-type expression of module transcripts in the neocortex. Heatmaps show expression of each module’s transcripts (rows) across 15 neocortical cell classes (columns) from the Allen Brain Cell Atlas^68^. 283 of the 284 module transcripts are detected in the atlas and shown. For each class, raw counts were summed over all neocortex cells, across subclasses, and expressed per million (pseudo-bulk CPM; **Methods**). The dashed line separates excitatory and inhibitory neuron types, and the solid line separates neuronal from non-neuronal cell classes. Color, each transcript’s log-transformed expression standardized across the 15 classes (z, clipped at ±2). The bar above each heatmap is the module mean of these values in each class (axis clipped at ±1.6). Within each panel, rows are ordered by clustering of the expression profiles, with non-neuronal-leaning transcripts at the bottom. For clarity, in M01 and M09, only a subset of transcripts are labeled; all module transcripts’ standardized expression scores by cell-type are reported in **Table S4**. Cell classes: L2/3 IT, L4/5 IT, L5 IT and L6 IT, layer 2/3–6 intratelencephalic neurons; L5 PT, layer 5 pyramidal-tract neurons (L5 ET in the atlas); L5/6 NP, layer 5/6 near-projecting neurons; L6 CT, layer 6 corticothalamic neurons (including L6b); Lamp5, Vip/Sncg, Sst and Pvalb, interneuron classes named for their marker genes (Lamp5; Vip and Sncg; somatostatin; parvalbumin and chandelier cells); Astro, astrocytes; Oligo, oligodendrocytes and their precursors; Micro, microglia and border-associated macrophages; VLMC/Endo, vascular leptomeningeal, endothelial and mural cells.

**Figure S5.**
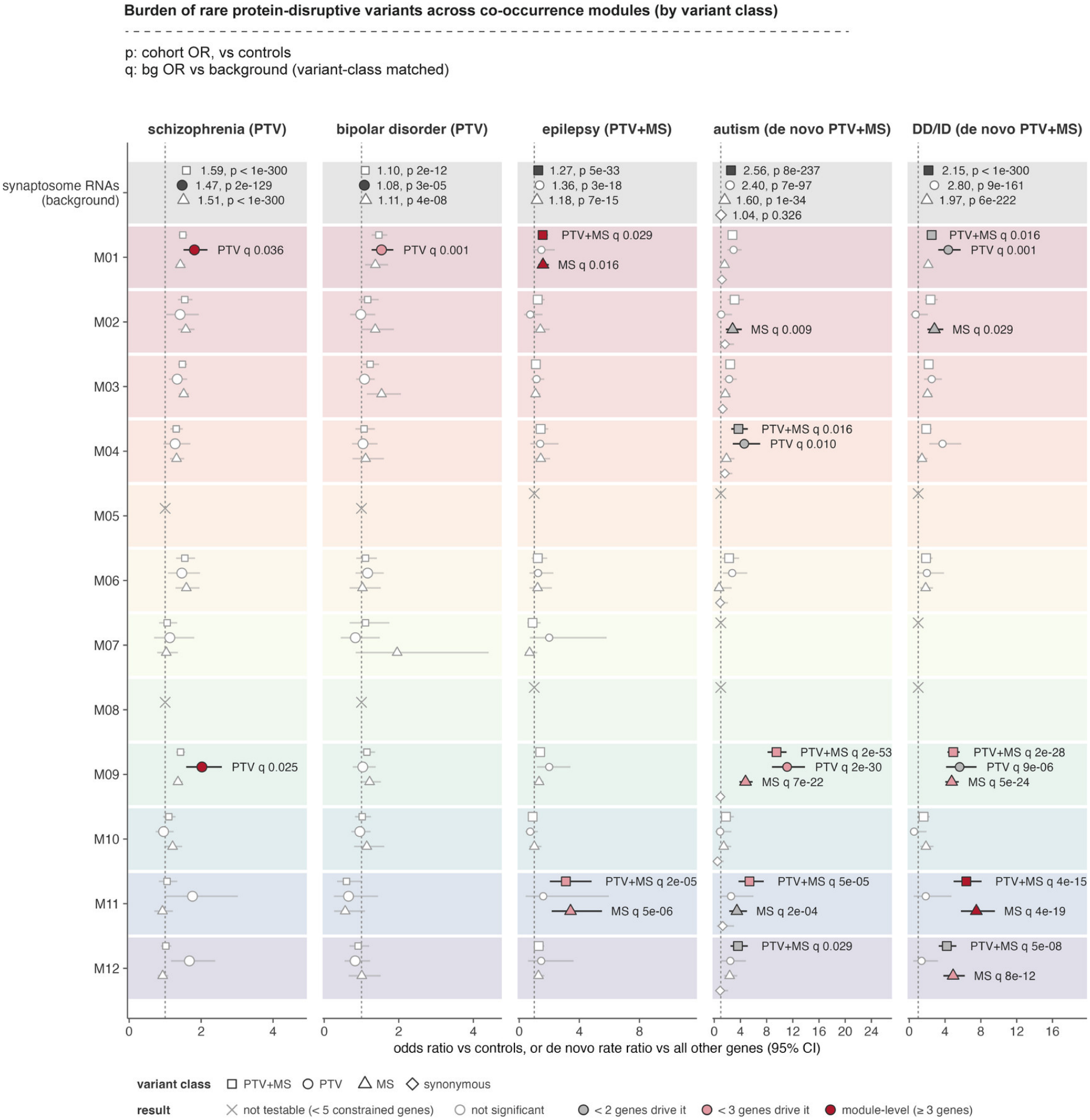
Screen for rare-variant burden across modules. Rare-variant burden of the 12 co-occurrence modules and the synaptosome background, split by variant class. Rows: the constrained genes of the 1,962-gene frame (background) and of each module. Columns: schizophrenia (SCHEMA), bipolar disorder (BipEx), and epilepsy (Epi25), odds ratio against cohort controls; autism (ASC) and DD/ID, de novo rate ratio against all other genes; 95% CI. Within each row, points give variant classes: PTV, protein-truncating; MS, missense passing each cohort’s threshold (MPC, missense badness, PolyPhen-2 and constraint^109^), ≥ 2 for schizophrenia, epilepsy and autism; damaging missense as classified by BipEx 2.0 for bipolar disorder, and all missense for DD/ID, whose call set lacks MPC annotation; PTV+MS, the two classes combined; synonymous variants (autism only), as a negative control. Fill gives each point’s own result against the rest of the background (Benjamini–Hochberg within cohort and class): open, not significant; gray, carried by one gene (fails leave-one-out); pink, carried by two (fails leave-two-out); red, module-level (≥ 3 genes). Crosses, modules with fewer than five constrained genes. Module labels give the class and q values; background labels give the ratio and p against cohort controls or all other genes. Dashed line, 1. Values in **Table S4** (burden, burden_byclass).

**Figure S6.**
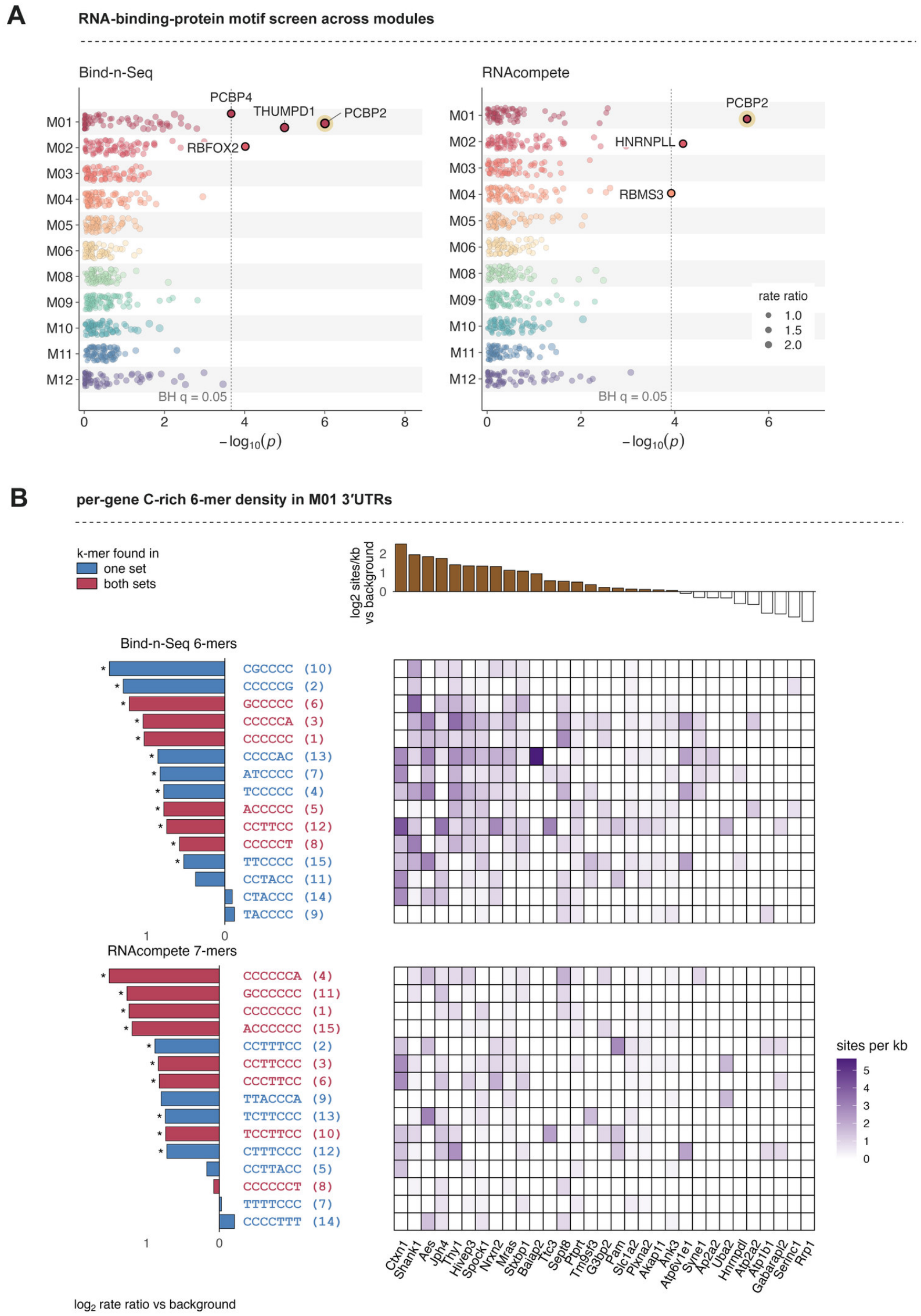
RNA-binding-protein motif enrichment across modules. (**A**) Each assay was analyzed separately (Bind-n-Seq, 869 tests; RNAcompete, 836 tests; Benjamini–Hochberg within each assay; dashed line, q = 0.05). PCBP2 × M01 (yellow halo) is the only pair that passes FDR in both (Bind-n-Seq rate ratio 1.68, q = 0.0009; RNAcompete rate ratio 1.64, q = 0.0024). THUMPD1 × M01, PCBP4 × M01 and RBFOX2 × M02 pass in Bind-n-Seq only (THUMPD1 and PCBP4 have no RNAcompete data; RBFOX2, p = 0.26 in RNAcompete). HNRNPLL × M02 and RBMS3 × M04 pass in RNAcompete only (HNRNPLL has no Bind-n-Seq data; RBMS3, p = 0.11 in Bind-n-Seq). (**B**) PCBP2 motif sets (top-15 k-mers in each assay) in M01 3′ UTRs. Top, each transcript’s PCBP2 site density relative to the background density (log_2_; Bind-n-Seq set). Heatmap, non-overlapping sites per kb in each M01 transcript (3′ UTRs ≥ 300 nt). Left bars, each k-mer’s own M01-vs-background rate ratio. Asterisk: BH q < 0.05 within the set; red, k-mers shared between assays (a Bind-n-Seq 6-mer contained in a top-15 RNAcompete 7-mer, 6 of 15, or a 7-mer containing one, 8 of 15).

